# FUSED-3D: Foundation-model-guided cross-dimensional distillation enables hierarchical 3D pathological assessment from patches to patients

**DOI:** 10.64898/2026.12.25.776800

**Authors:** Wentian Si, Minglu Sun, Dong Kuang, Fang Zhao, Xiang Li, Yanchen Liu, Shiqi Mao, Ying Liu, Xiantao Cao, Meng Zhang, Xiaoyan Wang, Binbing Liu, Dongyu Li, Yaqi Duan, Dong Chen, Yanli Xia, Yuchao Lu, Zhiyong Hu, Yajun Ruan, Yun Liu, Yanyi Huang, Chunhong Zheng, Jianbin Wang, Hui Xu, Guoping Wang, Peng Fei

**Author notes:** These authors contributed equally (Wentian Si, Minglu Sun, Dong Kuang, Fang Zhao).

## Abstract

3D pathology can reveal spatially heterogeneous lesions missed by conventional 2D section-based analysis. However, limited volumetric data and costly expert annotation remain major barriers to accurate 3D diagnosis. Here, we introduce FUSED-3D, a scalable framework that bridges local histopathological features and patient-level diagnosis by transferring knowledge from pretrained 2D pathology foundation models to 3D representations. Through semi-supervised decoupled sequential distillation and spatially informed 2D–3D feature aggregation, FUSED-3D transfers morphological and semantic knowledge to a lightweight 3D model, enabling data-efficient learning with minimal pathologist-annotated volumetric supervision. FUSED-3D consistently outperforms existing 3D baselines and achieves more accurate Gleason grading and tumor proportion estimation than conventional 2D clinical assessment in prostate cancer. Its interpretable 3D lesion maps reveal spatial heterogeneity and guide targeted pathological reassessment. Retrospective cohort analysis further uncovers previously concealed high-grade lesions, supporting patient-level grade upgrading and indicating an otherwise underestimated disease risk. FUSED-3D also generalizes to breast cancer, highlighting its potential for clinically compatible, pan-cancer 3D diagnosis and patient-level risk stratification.

## Introduction

Histopathological analysis is the gold standard for cancer diagnosis and grading. Human tissues are intrinsically three-dimensional (3D), yet conventional pathology relies on a limited number of thin two-dimensional (2D) sections, typically 3–5 μm thick, for diagnosis ^[1–5]^. In routine prostate needle biopsy, even when 10–12 cores or more are obtained, each core is typically represented by a single histological section. Studies of this standard 2D workflow have shown that each section typically captures less than 1% of the total biopsy volume ^[6,7]^. With systematic biopsy, the rate of missed diagnoses of clinically significant prostate cancer can reach 21% ^[8,9]^. When tumors are multifocal ^[10,11]^, spatially heterogeneous ^[12]^, or contain small but high-grade lesions, sparse sampling in 2D can leave lesions undetected ^[13]^. Missed lesions can lead to underestimation of Gleason grade ^[14]^ and inaccurate estimates of tumor proportion ^[15,16]^. Multiple clinical cohort studies have reported substantial discordance between prostate needle biopsy and prostatectomy findings ^[8,17,18]^, with a considerable proportion of cases upgraded after surgery ^[17,19]^. Together, these findings indicate that 2D sampling errors can distort patient risk assessment and treatment decisions, potentially affecting patients’ recurrence risk and quality of life ^[20–24]^. A central clinical question is whether 3D pathology can identify and localize high-grade lesions missed by routine sections and guide pathological reassessment to determine their impact on patient-level grading.

Compared with conventional 2D sections, 3D datasets provide continuous spatial information about tissue architecture and the distribution of lesions, offering a more comprehensive basis for pathological assessment ^[25,26]^. In recent years, combining tissue clearing, fluorescent labeling and virtual staining with light-sheet microscopy has enabled 3D imaging of intact tissue blocks with high structural fidelity and substantially advanced 3D pathology across multiple organs and disease contexts ^[27–32]^. These advances, however, have yet to translate into broadly usable clinical diagnostic applications. A single specimen typically yields hundreds to thousands of virtual sections and more than 10⁸ voxels ^[33]^. Reviewing these datasets slice by slice is time-consuming and labor-intensive for clinicians, making consistent and reliable 3D interpretation difficult within a diagnostic framework still organized predominantly around 2D sections ^[34,35]^. The bottleneck in clinical translation thus extends beyond acquiring 3D data to interpreting complex volumes accurately, efficiently and robustly ^[36,37]^. Clinical translation also requires integrating 3D analysis into existing pathology workflows to support diagnosis and guide targeted sectioning and other downstream procedures.

Recent studies in computational 3D pathology have begun to explore the diagnostic potential of volumetric information. TriPath ^[38]^, for example, uses weak supervision to link the 3D morphology of simulated needle biopsy samples to biochemical recurrence within five years after prostatectomy, an endpoint determined by an elevation in prostate-specific antigen. Linking tissue morphology directly to long-term recurrence, however, does not by itself disentangle treatment-related influences or establish an explicit chain of intermediate diagnostic evidence that can be verified histologically. The high cost of 3D annotation and limited sample sizes further constrain the development of fine-grained diagnostic models. M3D ^[39]^ was trained on more than 120,000 3D computed tomography image–text pairs, whereas assembling 3D pathology datasets at a comparable scale remains far more difficult. For pathologists, a coarse judgment such as whether a case is at high risk addresses only part of the assessment. They also need fine-grained outputs that support cancer grading, tumor proportion estimation and assessment of the spatial distribution of lesions, accompanied by evidence that they can interpret, review and verify ^[40–43]^.

Large annotated whole-slide image (WSI) datasets have enabled the development of a range of foundation models for 2D pathology. CONCH ^[44]^, one of the most representative and widely used of these models, has shown robust transfer across organs and downstream pathology tasks, as well as the ability to learn rich morphological and semantic representations ^[45]^. The knowledge learned by these models, however, remains largely tied to 2D sections, limiting their use in modeling the spatial structure of 3D pathology datasets.

SLIViT ^[46]^ combines a feature extractor pretrained on 2D images with slice-level feature aggregation to perform classification and regression across multiple 3D medical imaging modalities with limited annotations. To integrate information across sections more effectively, TRICARE ^[47]^ combines features from 2D pathology foundation models with context from adjacent sections to rank virtual sections by risk. This ranking helps pathologists prioritize suspicious regions and assess them more efficiently while retaining authority over final diagnostic decisions. Both approaches, however, rely on 2D slice encoding and feature fusion, leaving direct spatial modeling of volumetric data with 3D networks unaddressed. Work in computer vision has explored transferring knowledge from 2D images to 3D representations, including the use of 2D-pretrained models to supervise 3D networks for natural video tasks ^[48]^. Whereas natural video tasks focus primarily on temporal relationships between frames, 3D pathology requires modeling the spatial continuity of tissue. Diagnostically relevant information often resides in higher-order structures, including glandular morphology, the spatial organization of lesions and the tissue context of tumor invasion ^[6,49]^. These differences accentuate the representational gap between 2D and 3D pathology data, making it substantially more difficult to transfer knowledge across dimensions efficiently and reliably.

Here, we present a Foundation-model-gUided croSs-dimEnsional Distillation 3D framework, termed FUSED-3D, for 3D pathological assessment that transfers knowledge from 2D pathology foundation models to lightweight 3D models with minimal volumetric supervision. We evaluate FUSED-3D on prostate needle biopsy specimens at the patch, sample and patient levels. Through targeted pathological reassessment, we link the volumetric findings from local lesion recognition and whole-biopsy assessment to clinically interpretable evidence that supports the detection of high-grade lesions and patient-level grade reassessment. To facilitate the practical application of the framework, we also developed FUSED-3D Studio, an integrated software platform for interactive 3D visualization and diagnosis (Extended Data Fig. 1). Our main contributions are as follows.

1. We developed FUSED-3D to transfer the general morphological and semantic priors learned by a 2D pathology foundation model to a lightweight, readily deployable 3D student model. Through semi-supervised decoupled sequential distillation (S-DSD), this extensible framework enables efficient knowledge transfer and rapid adaptation to diverse 3D diagnostic tasks, consistently outperforming 3D models trained from scratch.
2. We introduced spatial adaptation of the 2D teacher (SAT), implemented through a dedicated slice-to-volume feature aggregator (SVFA) design. By integrating 2D teacher features from the slices sampled across multiple views, SVFA encodes slice orientation and relative depth, while an auxiliary masked reconstruction task further promotes volume-aware representations. These spatially informed representations provide effective supervision for cross-dimensional distillation, enabling 2D-derived knowledge to understand 3D tissue architecture and spatial relationships.
3. We demonstrate the clinical utility of FUSED-3D for sample-level assessment of whole prostate biopsies. Compared with conventional 2D selective sampling, FUSED-3D enables unbiased grading across the entire 3D biopsy and more accurate tumor proportion estimation. Its interpretable 3D lesion maps further reveal spatial tumor heterogeneity and guide targeted pathological reassessment. In a retrospective evaluation cohort, FUSED-3D identified previously unrecognized high-grade lesions concealed deep within biopsy tissue and guided targeted sectioning for pathologists’ reassessment, confirming patient-level grade upgrading. These findings highlight the potential of FUSED-3D to reveal lesions overlooked by conventional pathological assessment and bring comprehensive 3D assessment into existing clinical pathology workflows.

## Results

### Overview of the FUSED-3D workflow for hierarchical 3D pathology

Figure 1 provides an overview of the entire FUSED-3D workflow for 3D pathology, encompassing high-throughput sample preparation and data acquisition, cross-dimensional knowledge distillation, hierarchical 3D pathological assessment, and 3D-guided targeted pathological reassessment. The accompanying FUSED-3D Studio software enables interactive 3D visualization and quantification of detected lesions, facilitating the localization of concealed lesions and guiding targeted sectioning and subsequent pathological reassessment (Extended Data Fig. 1).

**Figure 1.**
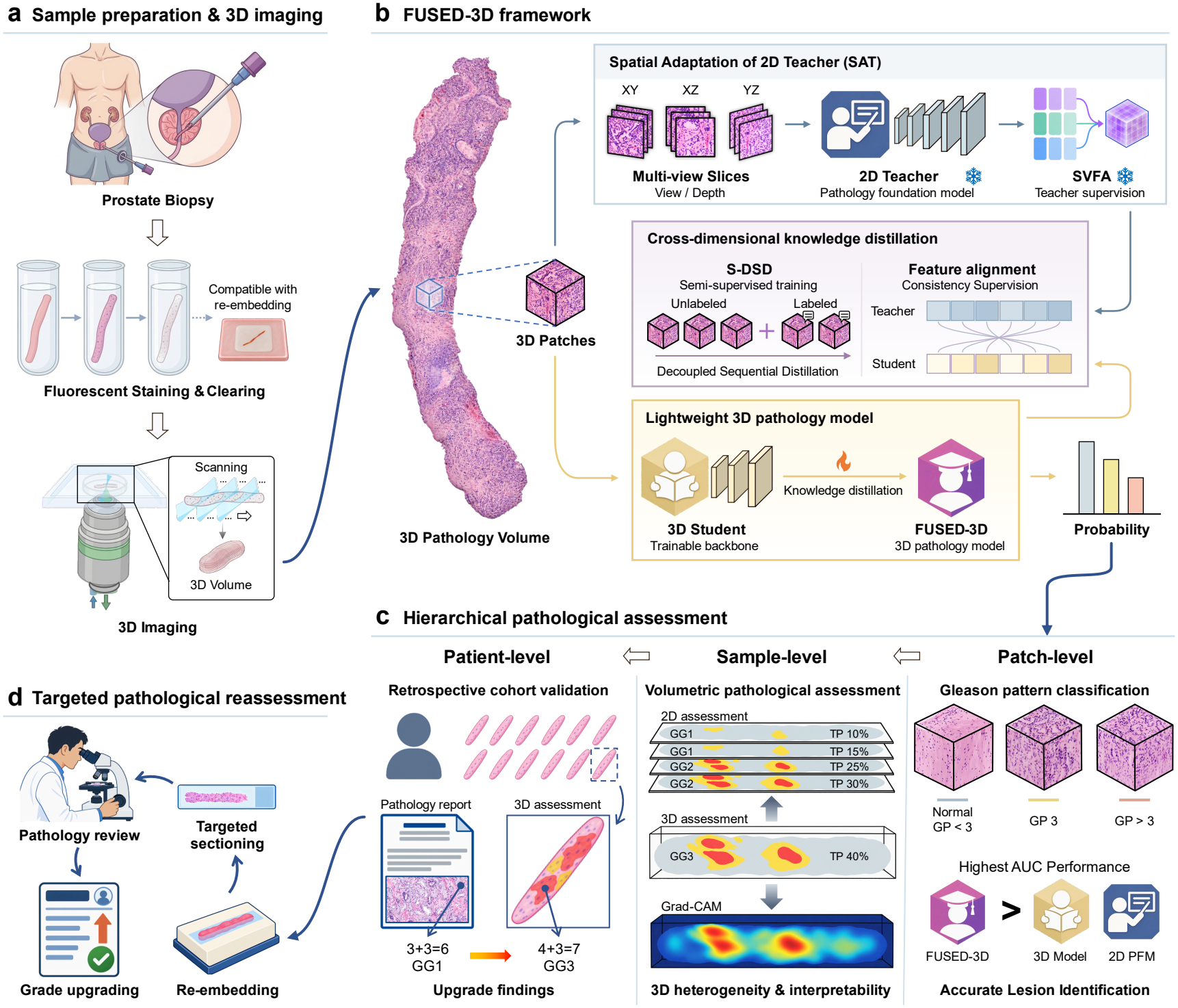
Overview of the FUSED-3D workflow for hierarchical 3D pathological assessment of biopsy specimens. (a) Sample preparation and 3D imaging. Following collection, prostate needle biopsy specimens are fluorescently stained to label cell nuclei and cytoplasm and optically cleared using a customized mild-DISCO-adapted protocol (m-DISCO) compatible with clinical formalin-fixed paraffin-embedded (FFPE) processing. The entire biopsies are then rapidly imaged by an oblique line scan (OLS) fluorescence microscope to generate volumetric datasets for downstream analysis. (b) FUSED-3D framework. Multi-view slice sampling enables a 2D pathology foundation model (PFM), pretrained on whole-slide images, to extract features from input 3D volumes. A slice-to-volume feature aggregator (SVFA) then integrates these features into volume-aware teacher representations. Together, these components implement spatial adaptation of the 2D teacher (SAT) and enable efficient semi-supervised decoupled sequential distillation (S-DSD), transferring the knowledge encoded in the teacher representations to a lightweight 3D pathology student model and thereby facilitating effective 3D representation learning with very limited 3D annotations. (c) Hierarchical pathological assessment. At the patch level, Gleason pattern (GP) classification supports accurate lesion identification. At the sample level, volumetric assessment of grade group (GG) and tumor proportion (TP) reveals spatial heterogeneity, complemented by gradient-weighted class activation mapping (Grad-CAM) for model interpretability. At the patient level, comparison of FUSED-3D predictions with pathological diagnoses identifies cases with potential grade upgrading. (d) Targeted pathological reassessment. FFPE blocks undergo targeted sectioning at sites corresponding to previously concealed lesions identified by FUSED-3D. Pathologists review the resulting sections to independently verify the newly identified lesions and the associated patient-level grade upgrading.

For 3D imaging (Fig. 1a), we prepared intact prostate needle biopsy specimens using an efficient workflow comprising nuclear and cytoplasmic fluorescent labeling ^[50]^ followed by mild tissue clearing with a customized mild-DISCO-adapted protocol (m-DISCO) compatible with subsequent formalin-fixed paraffin-embedded (FFPE) re-embedding and re-sectioning ^[27]^ (Extended Data Fig. 2). High-resolution volumetric images were then acquired using a custom-built oblique line scan (OLS) fluorescence microscope ^[28]^. Virtual staining ^[29]^ converted the resulting dual-channel fluorescence images into volumetric datasets that closely resembled conventional hematoxylin and eosin (H&E)-stained sections. For cross-dimensional distillation, FUSED-3D uses SAT to convert slice features from a frozen 2D pathology foundation model into volume-aware soft labels. The SVFA encodes slice orientation and relative depth during aggregation. S-DSD first aligns the lightweight 3D student’s features with these soft labels on labeled and unlabeled patches, then combines feature alignment with hard-label classification on a small expert-annotated subset (Fig. 1b). This schedule helps mitigate performance limitations when 3D annotations are scarce.

To support clinical application, FUSED-3D enables pathological assessment at the patch, sample and patient levels (Fig. 1c). Based on expert-annotated masks, FUSED-3D first classified each identified lesion patch in the biopsy into one of three categories by Gleason pattern (GP): (i) normal tissue or low-grade regions (GP < 3), (ii) intermediate-grade lesions (GP = 3), or (iii) high-grade lesions (GP = 4 or 5). At the sample level, the model aggregates patch-level predictions across each biopsy volume to estimate the World Health Organization/International Society of Urological Pathology (WHO/ISUP) grade group (GG) ^[51]^, quantify volumetric tumor proportion (TP), and generate a continuous 3D risk map. At the patient level, FUSED-3D analyzed a retrospective evaluation cohort of 156 archived FFPE prostate needle biopsy blocks from 13 patients and a control cohort of 36 blocks from 3 patients, comparing FUSED-3D predictions with historical pathological diagnoses to identify cases potentially subject to grade upgrading. This hierarchical analysis links local tissue morphology and 3D tumor distribution to patient-level pathological grading, providing a comprehensive and interpretable basis for clinical diagnosis.

Beyond hierarchical 3D diagnosis, FUSED-3D also guides targeted sectioning of FFPE tissue blocks at sites of previously concealed lesions, enabling pathological reassessment and independent validation of FUSED-3D-predicted patient-level grade upgrading based on these newly identified lesions (Fig. 1d).

### Construction of 3D prostate needle biopsy datasets

We assembled a 3D prostate needle biopsy dataset from in-house acquisitions and publicly available volumetric pathology data (Extended Data Table 1). Before FUSED-3D inference, all images underwent standardized preprocessing and enhancement to improve image quality, including background correction, denoising and virtual staining (Methods). Virtual staining mapped dual-channel fluorescence signals into an H&E-like color space while preserving key morphological structures and the diagnostically relevant detail needed for annotation and analysis (additional paired images in Extended Data Fig. 3). Four qualified genitourinary pathologists then reviewed a subset of the virtually stained volumes and annotated tissue regions by GP. These annotations provided ground-truth labels for model training and evaluation (Fig. 2a).

**Figure 2.**
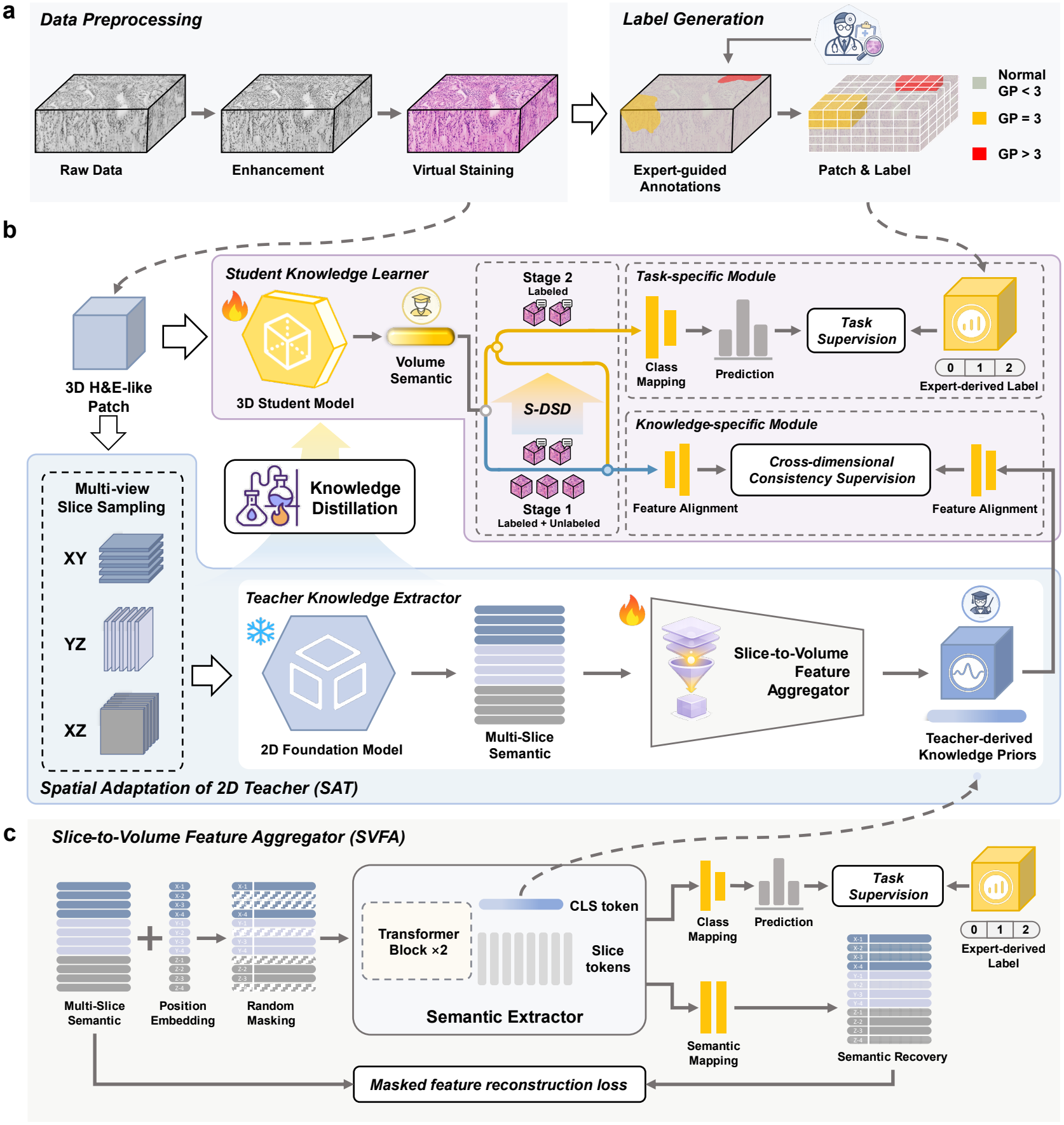
Design of the cross-dimensional knowledge distillation framework of FUSED-3D. (a) Data preprocessing and patch label generation. Raw 3D pathology volumes undergo enhancement, virtual staining and annotation in sequence before being partitioned into labeled 3D patches. (b) Overall training framework. The 3D student learns volumetric representations directly from hematoxylin and eosin (H&E)-like patches. In the teacher branch, a pretrained 2D pathology foundation model encodes slices sampled from the same patches in three orthogonal orientations. Spatial adaptation of the 2D teacher (SAT) aggregates these slice features into volumetric priors. Semi-supervised decoupled sequential distillation (S-DSD) uses these priors to pretrain the student on labeled and unlabeled patches, then continues training on labeled patches alone with added class supervision. (c) Slice-to-volume feature aggregator (SVFA). Semantic features from multiple slices are combined with positional embeddings and passed to a Transformer module, which produces an aggregated volumetric semantic representation. The classification (CLS) token is mapped to class predictions, whereas the slice tokens are used to reconstruct semantic features.

Using an in-house graphical user interface (GUI) for annotation (Extended Data Fig. 4), each pathologist independently examined tissue architecture, selected key slices according to axial variation in the lesions and delineated regions by GP. The slice annotations were interpolated axially to generate pseudo-3D masks, which the pathologists visually reviewed and corrected with additional local annotations as needed. They then cross-reviewed the independently generated annotations and resolved discrepancies through discussion. This yielded a consensus pseudo-3D reference for the spatial distribution and volumetric composition of GPs in each biopsy (Methods).

We divided each biopsy volume into non-overlapping patches of 112 × 112 × 112 voxels and assigned hard labels from the consensus masks using the tissue-composition and dominant-GP criteria in Methods. The three classes were normal tissue or GP < 3, GP = 3 and GP > 3. For sample-level assessment, we calculated whole-biopsy GP volume fractions to estimate the 3D Gleason score and tumor proportion. The pathologists’ original 2D slice annotations provided a reference for 2D clinical diagnosis. We drew both patch-level and sample-level test sets from the public PCa_Bx_3Dpathology dataset, with 59 cancer-positive specimens in the sample-level evaluation. Training used in-house specimens and a small, separately selected subset of the same public dataset.

### Architecture and training strategy of FUSED-3D

FUSED-3D transfers morphological and semantic priors from a frozen 2D pathology foundation model pretrained on large-scale WSI datasets to a lightweight 3D student (Fig. 2b). We partition each volume into spatially contiguous 3D patches, which the student encodes directly. For each patch, the teacher encodes 2D slices sampled along three orthogonal axes, yielding a sequence of semantic features. During distillation, feature-level consistency supervision progressively aligns the student’s representations with the teacher’s feature distribution across both local texture and high-level semantics.

To convert this sequence into high-quality teacher-derived priors (soft labels), we developed SAT with the SVFA. SVFA uses positional encodings of slice plane and relative depth to model spatial relationships. During training, SVFA uses a dedicated reconstruction branch to recover randomly masked slice features from the remaining observations, encouraging it to infer volumetric context from partial inputs (Fig. 2c). The resulting features retain the teacher’s discriminative semantic information and serve as volume-aware soft labels for the student.

We project teacher and student features into a shared high-dimensional space, where feature-level consistency progressively aligns the student’s feature distribution with the teacher’s and avoids the need for one-to-one geometric correspondence. The local morphology shared by 2D sections and 3D volumes allows the student to learn from the teacher’s representations of texture, tissue structure and higher-level semantics. Direct volumetric encoding could model through-plane continuity and mitigate sampling bias and the loss of structural context in sparse 2D sections. Consequently, the teacher serves as an additional source of feature supervision, complementing the self-supervised reconstruction objective. At inference, the lightweight 3D student alone generates predictions, maintaining computational efficiency for clinical deployment.

In basic parallel distillation (BPD), we optimize classification and feature alignment jointly from the start, using expert-derived hard labels and teacher-derived soft labels, respectively. This joint schedule is intended to stabilize optimization and support discrimination and generalization with limited 3D annotations. To initialize the student with teacher-derived features more effectively, we developed decoupled sequential distillation (DSD), which uses soft labels alone in the first stage. Once the representation space stabilizes and provides a suitable initialization, hard-label task supervision is introduced for discriminative fine-tuning. This schedule mitigates early overfitting to annotation-induced decision boundaries, reducing the risk of convergence to suboptimal local minima.

To expose the student to a broader range of tissue morphologies and spatial structures without additional manual annotation, we extended DSD to S-DSD, using soft labels from SAT to pretrain the student on labeled 3D patches and a large pool of unlabeled patches. We then continue feature alignment on expert-annotated 3D patches alone and add hard-label classification (Fig. 2b and Methods). This strategy substantially improves model robustness and generalization with limited 3D annotations, yielding a more discriminative volumetric feature space that supports accurate downstream Gleason grading and tumor proportion estimation.

### Performance on patch-level test sets

To determine how well FUSED-3D distinguishes local histopathological patterns, we evaluated it on an independent test set of 3D patches with expert annotations as ground truth. The three classes reflected glandular differentiation, from normal/low risk (normal tissue or GP < 3) through intermediate risk (GP = 3) to high risk (GP > 3).

The confusion matrix showed pronounced diagonal dominance, indicating that FUSED-3D accurately distinguished local histopathological patterns (Fig. 3a). Classification was particularly strong for the prognostically important high-risk class. Only 73 of 3,348 high-risk patches (2.18%) were assigned to normal/low risk, suggesting that FUSED-3D may help limit clinically consequential undergrading ^[52]^. Most remaining errors occurred between the normal/low-risk class and intermediate risk. This pattern may reflect morphological overlap between well-differentiated carcinoma and benign glandular mimics such as atypical adenomatous hyperplasia, a recognized challenge in histopathological assessment ^[53]^.

**Figure 3.**
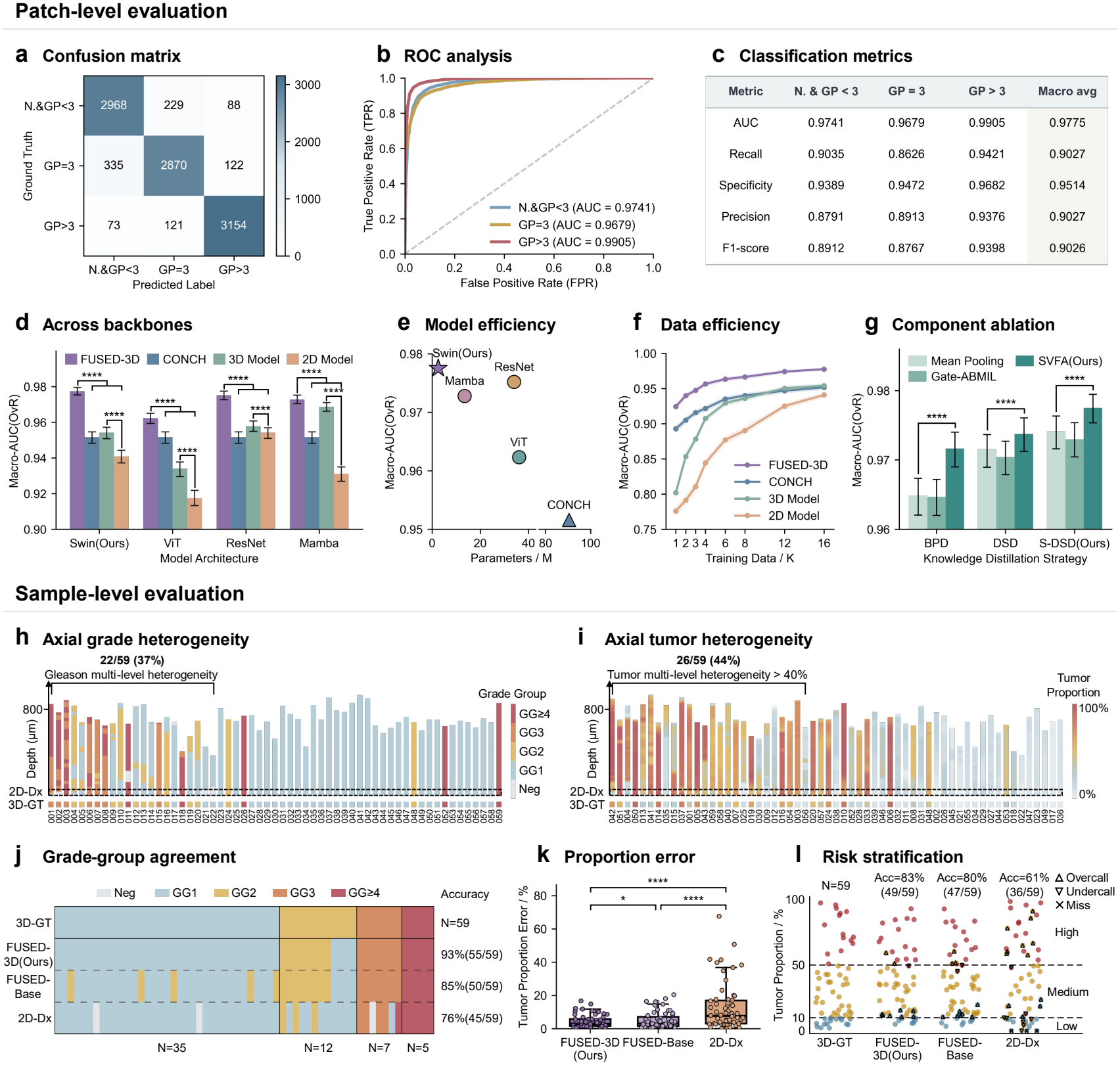
Benchmarking FUSED-3D performance at patch and sample levels. (a) Confusion matrix for patch-level classification. N. denotes normal tissue and GP denotes Gleason pattern. (b) Receiver operating characteristic (ROC) curves for the three patch-level classes. (c) Summary of patch-level classification metrics. (d) Performance of FUSED-3D and backbone-matched baselines. (e) Parameter counts and performance across methods. (f) Data efficiency across training set sizes. (g) Ablation of training strategies and feature aggregation modules. (h, i) Axial heterogeneity in 3D biopsies, shown by variation with depth in International Society of Urological Pathology (ISUP) grade group (h) and tumor proportion (i). In h, the lower bar plots compare diagnoses from the simulated 2D clinical diagnosis baseline (2D-Dx) with 3D ground truth (3D-GT). The 2D-Dx diagnoses were obtained from the axial section in which the complete tissue cross-section appears. In i, heatmap colors range from normal tissue (gray) to 100% tumor proportion (red). (j) Sample-level grade group predictions across methods. In h and j, grade group (GG) ≥ 4 denotes the combined GG4 and GG5 category. (k) Sample-level tumor proportion estimation errors across methods. In k: boxes, interquartile ranges (IQRs); center lines, medians; whiskers, 1.5×IQR; dots, individual specimens. (l) Sample-level risk stratification by tumor proportion across methods. In d–g, performance is reported as mean macro-averaged areas under the ROC curve (AUCs) calculated using a one-versus-rest (OvR) approach; in d and f, “3D Model” and “2D Model” denote the matched non-distilled 3D baseline and the slice-wise 2D baseline, and “CONCH” denotes the frozen CONCH teacher. The 95% confidence intervals (CIs) were obtained by stratified paired bootstrapping (B = 100,000). Statistical significance was assessed using two-sided paired bootstrap tests with Holm–Bonferroni correction (**** P < 0.0001). In k, statistical significance was assessed using a two-sided Wilcoxon signed-rank test with Holm–Bonferroni correction (* P < 0.05, **** P < 0.0001).

We next used receiver operating characteristic (ROC) analysis to quantify discrimination for each class (Fig. 3b). The high-risk ROC curve reached high true-positive rates (TPRs) at very low false-positive rates (FPRs) and had the largest area under the curve (AUC = 0.9905). AUCs were also high for normal/low risk (0.9741) and intermediate risk (0.9679). The high-risk class had the highest value for each class-specific metric in Fig. 3c, including a sensitivity (recall) of 0.9421 and a high specificity of 0.9682.

To assess internal stability, we performed random five-fold cross-validation at the patch level within the development set. Class-specific metrics remained high, and the macro-averaged one-versus-rest (OvR) AUC varied little across folds (0.9795 ± 0.0008, mean ± s.d., Extended Data Fig. 5). These findings support the ability of the cross-dimensional distillation framework to distinguish prognostically relevant high-risk tissue at the patch level, providing a basis for whole-sample Gleason grading and tumor proportion estimation.

### Comparison with baseline models

To test whether the advantage of distillation extended across architectures, we compared FUSED-3D with backbone-matched 2D and 3D models and with the CONCH teacher (Fig. 3d). We tested Swin Transformer (Swin), Vision Transformer (ViT), ResNet and Mamba ^[54–57]^. For each backbone, the distilled 3D student outperformed both the matched non-distilled 3D baseline and the 2D teacher. The best-performing configuration used Swin and achieved a macro-averaged AUC of 0.978, compared with 0.954 for the matched 3D baseline and 0.952 for CONCH. Notably, when the backbone was held constant, the 3D models also outperformed their slice-wise 2D counterparts, indicating that directly modeling volumetric structure confers an advantage over slice-wise 2D modeling. Together, these comparisons suggest that FUSED-3D benefits from directly modeling volumetric tissue structure and transferring priors from large-scale 2D pretraining. In internal five-fold cross-validation on the 3D patch dataset, macro-averaged AUC trends were consistent across folds for the Swin configurations (Extended Data Fig. 6).

We next examined the trade-off between AUC and parameter count, a consideration for clinical deployment (Fig. 3e). All distilled students surpassed the 2D teacher in AUC with substantially fewer parameters, showing that cross-dimensional distillation can yield discriminative 3D representations in smaller models that may require less computation. Swin-based FUSED-3D achieved an AUC of 0.978 with 2.50 million parameters. Its hierarchical window-based attention may help capture features from cellular microenvironments to glandular structures ^[56]^. Mamba also showed promise as a lightweight backbone and may benefit from targeted 3D adaptation ^[57]^. We selected Swin-based FUSED-3D as the default for subsequent experiments to balance stability and efficiency.

Using Swin, we compared patch dimensions of 224 × 224 × 224, 112 × 112 × 112 and 56 × 56 × 56 voxels for patch-level classification. Patches of 112 × 112 × 112 voxels performed best overall and became the default (Extended Data Fig. 7). We compared FUSED-3D with CONCH by varying N, the number of slices sampled along each of three orthogonal axes (Extended Data Fig. 8). CONCH generally improved with denser sampling and approached a plateau at N = 5. It peaked at N = 56, with a statistically nonsignificant difference from N = 5. FUSED-3D peaked at N = 5 and had slightly lower AUCs at denser settings. Denser sampling can introduce substantial redundancy and increase computation. It may also smooth the aggregated teacher features, making SVFA harder to optimize. We therefore used N = 5, yielding K = 3N = 15 slices, as the default.

We repeated the comparison using raw dual-channel fluorescence and virtually stained H&E-like volumes (Extended Data Fig. 9). FUSED-3D outperformed all baselines with both inputs. CONCH showed the largest decrease on raw fluorescence, consistent with a gap relative to its H&E pretraining domain. The non-distilled 3D baseline changed little across modalities, consistent with end-to-end volumetric learning from task labels alone. The slice-wise 2D baseline declined modestly on raw fluorescence, which may reflect slice-wise encoding and limited modeling of cross-slice relationships. The smaller decline for FUSED-3D relative to CONCH suggests that task supervision and volumetric modeling help the student adapt to fluorescence, with residual dependence on the teacher’s H&E domain.

Given the cost of clinical annotation, we assessed performance as we progressively reduced the labeled training set for the selected configuration from 16,000 to 1,000 patches (Fig. 3f). At each size, we retrained SVFA on the same labeled subset used to train the student and froze it for distillation. At 12,000 labeled patches, the non-distilled 3D baseline surpassed CONCH (AUCs of approximately 0.950 and 0.947, respectively), and this ordering persisted at 16,000. This suggests that volumetric context can provide more discriminative information than slice-wise features when sufficient labels are available. With fewer than 4,000 labeled patches, the non-distilled 3D baseline declined markedly and fell below CONCH. FUSED-3D led at every tested size, achieving an AUC of 0.924 at 1,000 labeled patches, compared with 0.802 for the non-distilled 3D baseline. This advantage suggests that cross-dimensional distillation can help exploit the diagnostic information in volumetric data and reduce the reliance of 3D models on large annotated datasets when clinical annotation is costly.

### Ablation studies of feature aggregation mechanisms and knowledge distillation strategies

To assess the contribution of feature aggregation within SAT, we compared SVFA with mean pooling and Gate-ABMIL ^[47,58]^, an attention-based method widely used in weakly supervised pathology, on the patch-level test set (Fig. 3g). SVFA outperformed both baselines under each distillation strategy (P < 0.0001). This advantage may reflect the explicit encoding of slice geometry. Mean pooling and the attention-weighted fusion of Gate-ABMIL treat slice features as an unordered set. SVFA encodes the orientation and relative depth of each slice through positional embeddings, retaining information about spatial continuity and axial structure during aggregation. The resulting volume-aware teacher priors provide discriminative supervision that helps the 3D student learn robust volumetric representations. We also conducted ablation studies on SVFA components and the masking ratio (Extended Data Fig. 10).

We then compared the distillation strategies. With SVFA held fixed, BPD yielded a macro-averaged AUC of 0.972. DSD raised the AUC to 0.974 (P < 0.0001 versus BPD). This difference is consistent with the hypothesis that early cross-dimensional alignment stabilizes the representation space before the student learns from potentially noisy hard labels, reducing optimization instability. By extending the first stage to unlabeled 3D patches, S-DSD achieved the highest AUC (0.978, P < 0.0001 versus DSD). This gain suggests that extending soft supervision to unlabeled patches may help the model generalize across heterogeneous pathological morphologies. Comparisons of both aggregation mechanisms and distillation strategies showed consistent trends in macro-averaged AUC across folds, supporting the stability of the ablation findings in internal patch-level validation (Extended Data Fig. 11).

For subsequent sample-level analyses, we used FUSED-Base, which combines BPD with mean pooling. On the patch-level test set, the AUC increased from 0.965 for FUSED-Base to 0.978 for the full FUSED-3D configuration with S-DSD and SVFA. This gain illustrates the cumulative benefit of optimizing both feature aggregation and distillation.

### Axial heterogeneity in grade groups and tumor proportion across 3D biopsy specimens

To quantify axial heterogeneity in prostate cancer and assess its implications for clinical single-section sampling, we extended our analysis from individual patches to 59 whole biopsies using expert-derived voxel-level reference annotations.

In the axial profiles (Fig. 3h), 22 of 59 biopsies (37%) showed depth-dependent differences in GG. The bar plots below these profiles further compare the simulated 2D clinical diagnosis baseline (2D-Dx), which used histology from one axial section per biopsy, with the whole-volume reference. A shallow section could, for example, yield GG1 in a biopsy with GG3 at greater depth. This illustrates how sampling at a single depth can miss higher-grade lesions and lead to undergrading, with potential consequences for patient risk assessment.

The heatmaps showed even more pronounced axial heterogeneity in TP, with abrupt changes between adjacent sections (Fig. 3i). In 26 of 59 specimens (44%), the highest and lowest section-level TP values differed by more than 40 percentage points. In some biopsies, TP ranged from 0% in entirely normal sections (gray) to 100% in sections fully involved by tumor (red). Given the prognostic relevance of tumor burden ^[59]^, such variation may introduce substantial uncertainty into patient risk stratification when TP is estimated from a single section. Extended Data Fig. 12 shows the heterogeneous subsets from Fig. 3h and i. In representative biopsies, paired axial sections at different depths illustrate marked differences in GG, TP or both.

### Comparison with 2D clinical diagnosis baseline

We next assessed whether whole-volume analysis could reduce sample-level errors associated with sparse 2D sampling. Using expert-derived 3D ground truth (3D-GT) as the reference, we compared FUSED-3D with FUSED-Base and the simulated 2D-Dx for GG assignment and TP estimation. We evaluated GG1, GG2 and GG3 separately and combined GG4 and GG5 as GG ≥ 4 (Fig. 3j). This category encompasses poorly differentiated or undifferentiated high-grade disease (Gleason scores 8–10) ^[60]^ and reflects our focus on upgrades from lower initial grades.

FUSED-3D showed the highest agreement with 3D-GT, correctly grading 93% (55/59) of specimens, compared with 85% (50/59) for FUSED-Base and 76% (45/59) for 2D-Dx (Fig. 3j). All five specimens in the GG ≥ 4 reference category were GG4. The gain in grading accuracy over FUSED-Base supports the effectiveness of the complete distillation framework. Undergrading accounted for most 2D-Dx errors, as single sections missed higher-grade tumor regions at other depths in many GG2 or GG3 specimens. By reducing such undergrading, whole-volume analysis could support more accurate and objective patient risk stratification.

The advantage of FUSED-3D extended to TP estimation, with a mean absolute error (MAE) of 4.50 percentage points relative to 3D-GT, compared with 5.22 for FUSED-Base (P < 0.05) and 12.93 for 2D-Dx (P < 0.0001) (Fig. 3k). In some specimens, the 2D-Dx estimate differed from whole-sample TP by more than 40 percentage points, illustrating how a single section can misrepresent the extent of tumor involvement. A supplementary analysis likewise favored FUSED-3D over FUSED-Base, with higher sample-level F1 scores for three-class patch classification (P < 0.01, Extended Data Fig. 13).

Given the relevance of tumor proportion to clinical risk assessment and management ^[21,61,62]^, we examined how these differences affected TP-based stratification. We used the same pathologist-confirmed thresholds for 2D and 3D assessments, assigning specimens to low (<10%), intermediate (10–50%) or high (>50%) TP (Fig. 3l). FUSED-3D achieved the highest stratification accuracy at 83% (49/59), compared with 80% (47/59) for FUSED-Base and 61% (36/59) for 2D-Dx. It correctly stratified most specimens misclassified by 2D-Dx, for which underestimation was common (downward triangles in Fig. 3l). Upward triangles denote overestimation, and crosses mark tumor-positive specimens assigned 0% TP. Three such misses occurred with 2D-Dx, consistent with the sampled sections failing to intersect tumor-containing regions.

These improvements in sample-level grading and TP estimation support the potential use of FUSED-3D to aid pathological assessment and provide a basis for subsequent patient-level analyses and targeted pathological reassessment.

### Sample-level visualization and interpretability of 3D lesions

To illustrate how FUSED-3D localizes lesions across depths and provides spatial context for interpreting its predictions, we examined an intact, fresh prostate needle biopsy collected by our group outside the Fig. 3 cohort. We compared the reconstructed lesion distribution, obtained by merging patch-level predicted masks into a spatially continuous 3D volume, with 3D-GT and mapped model attributions throughout the biopsy (Fig. 4).

**Figure 4.**
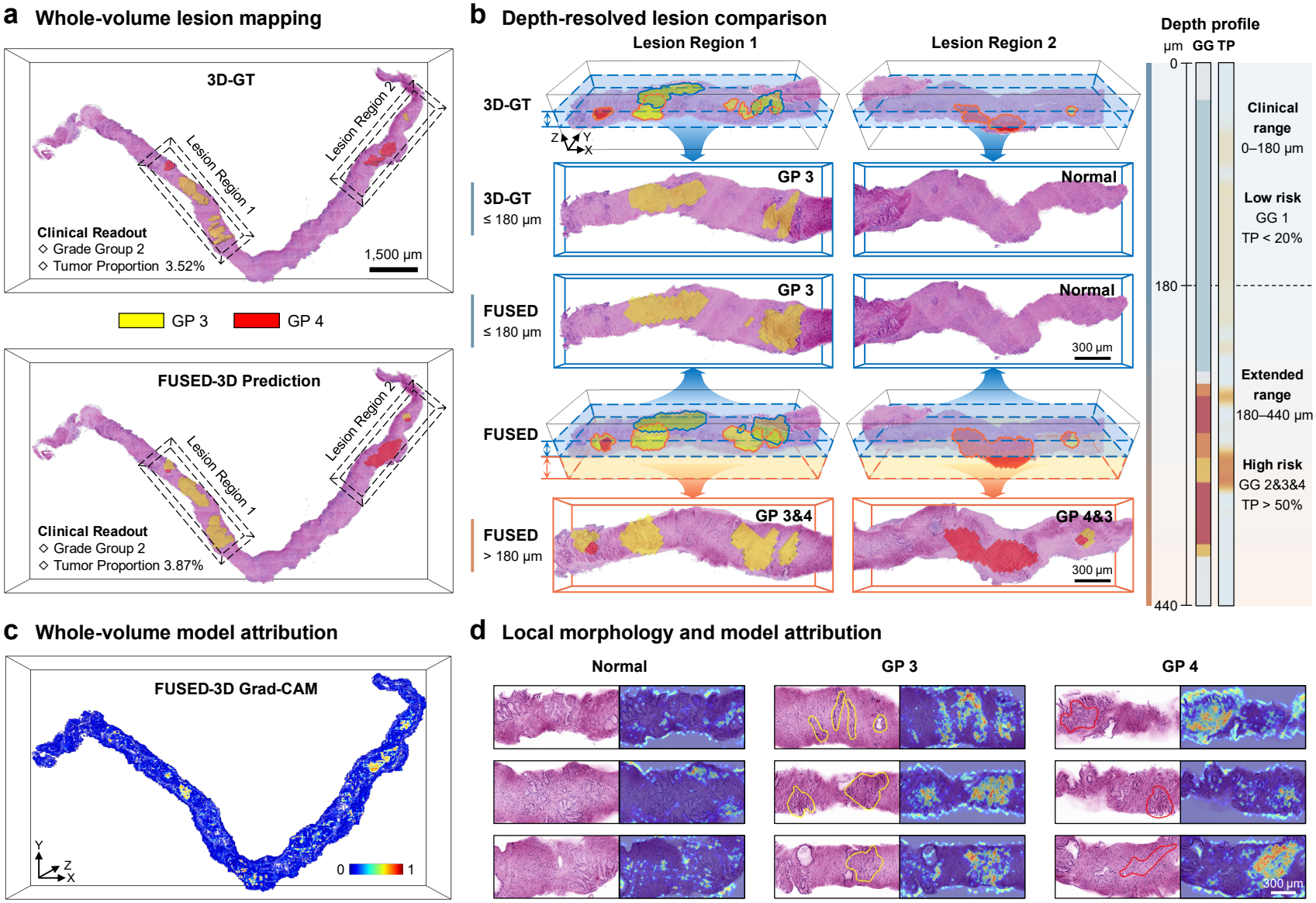
Visualization of 3D lesion mapping, axial heterogeneity, and model interpretability. All views are from a single intact, fresh prostate needle biopsy specimen collected by our group. This specimen was separate from the cohort evaluated in Fig. 3. (a) Representative whole-volume renderings compare expert-derived 3D ground truth (3D-GT) with FUSED-3D predictions, showing lesion distributions throughout the biopsy core alongside the corresponding sample-level grade group and tumor proportion. Dashed boxes mark the lesion regions enlarged in b. (b) Enlarged views of representative lesion regions illustrate how diagnostic interpretation varies with depth. For each region, rows 1 and 4 show the 3D lesion distributions from 3D-GT and FUSED-3D predictions, respectively. Rows 2 and 3 show the corresponding views of 3D-GT and FUSED-3D predictions, respectively, within the same simulated 2D sectioning range (0–180 μm). Row 5 shows FUSED-3D predictions for each region beyond the simulated 2D sectioning range (>180 μm). The depth color bars on the right summarize the 3D-GT grade group (GG) and tumor proportion (TP) at different depths, using the same definitions and colors as in Fig. 3h and i. These views suggest that limited 2D sectioning may capture only part of the tumor extent and grade composition, whereas 3D analysis can reveal additional tumor proportion and higher-grade components. (c) Sample-level 3D heatmaps of FUSED-3D responses obtained by gradient-weighted class activation mapping (Grad-CAM). The heatmaps are rendered in the original specimen coordinate system and normalized to a range of 0–1. (d) Representative cross-sections of normal tissue and regions with Gleason patterns (GP) 3 and 4, with corresponding Grad-CAM maps. High activation is concentrated primarily in suspicious lesions, supporting the spatial interpretability of the predictions. Scale bars, 1,500 μm (a) and 300 μm (b, d).

Across the whole biopsy, the reconstructed distribution closely matched the lesion map and extent in 3D-GT and agreed with the reference sample-level diagnosis. This correspondence illustrates how patch-to-sample mapping can integrate local predictions into a coherent 3D lesion map (Fig. 4a). In two representative lesion regions, the magnified reference and predicted maps also showed similar lesion locations (Fig. 4b, rows 1 and 4). Within the simulated 2D sectioning range (0–180 μm), both maps showed low-grade disease in one region and normal tissue in the other (Fig. 4b, rows 2 and 3). The corresponding 3D-GT depth profiles indicated GG1 and a tumor proportion below 20%. Across the full 3D depth range, FUSED-3D localized additional higher-grade components (Fig. 4b, row 5), consistent with the deeper 3D-GT profiles, which showed GG2, GG3 and GG4, with tumor proportion exceeding 50% at some depths. Sections taken within the simulated 2D range were therefore less likely to intersect these higher-grade components, which could lead to missed disease or undergrading.

To assess whether model attributions aligned with suspicious lesions, we applied sample-level 3D gradient-weighted class activation mapping (Grad-CAM) ^[63]^. Regions with strong positive attribution clustered around suspicious lesions in the whole-biopsy rendering (Fig. 4c). Representative cross-sections included normal tissue and regions with Gleason patterns 3 and 4 (GP3 and GP4). In these views, stronger responses localized to suspicious lesions and adjacent diagnostically relevant structures, with weaker activation in the background and morphologically unremarkable tissue (Fig. 4d). This localization was consistent with the use of lesion-related structural cues for sample-level prediction and provided spatial evidence to aid interpretation of the diagnostic outputs.

In this fresh biopsy, the 3D maps allowed visual review of lesion locations and depth-dependent heterogeneity alongside the sample-level grade group and tumor proportion estimates. The lesion-focused Grad-CAM responses complemented the lesion reconstruction by indicating where diagnostically relevant morphology and tissue structure may have contributed to the predictions.

### FUSED-3D-guided pathological reassessment reveals patient-level grade upgrading

Following the sample-level evaluation, we asked whether FUSED-3D could localize higher-grade components missed or underestimated in the original biopsy assessment. Such findings may affect active surveillance and treatment selection for patients initially assigned lower grades ^[21,62,64–67]^. After fine-tuning FUSED-3D on FFPE blocks from a separate group of patients, we applied it to the retrospective evaluation cohort of 156 archived FFPE prostate needle biopsy blocks from 13 patients. FUSED-3D predictions guided the order of review and the choice of sectioning planes. We re-embedded the biopsy blocks and expert pathologists then reviewed the new H&E-stained sections (Fig. 5a).

**Figure 5.**
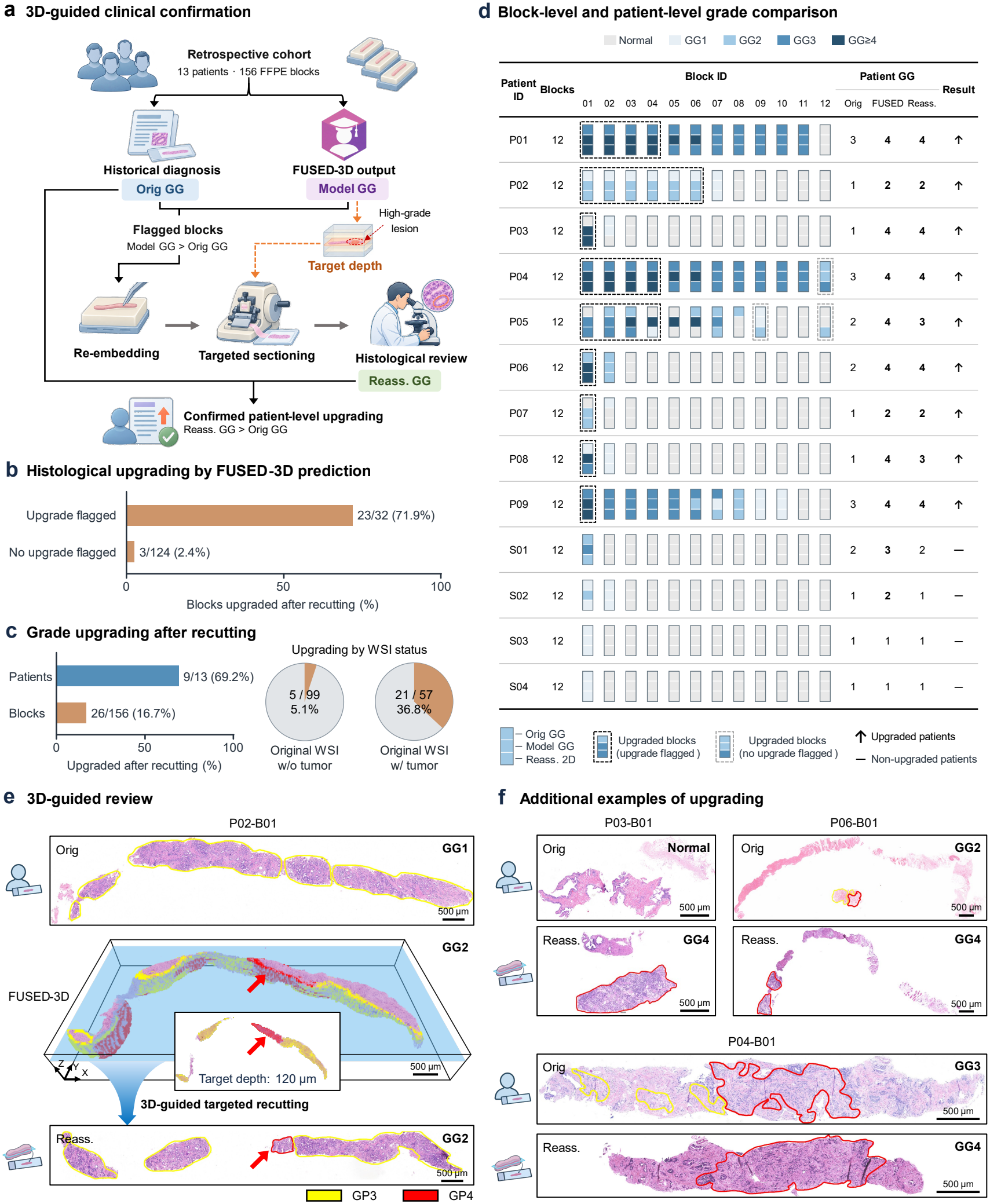
Identification of grade upgrading through FUSED-3D-guided pathological reassessment in a retrospective prostate cancer cohort. (a) Retrospective validation workflow. Formalin-fixed paraffin-embedded (FFPE) blocks for which FUSED-3D predicted a grade group (GG) above the original block grade were prioritized for re-embedding and 3D-guided targeted sectioning. The remaining blocks were re-embedded and recut for comparison. Pathologists reviewed the resulting hematoxylin and eosin (H&E)-stained sections to verify grade changes. (b) Histological upgrading by FUSED-3D prediction. Bars show the proportion of blocks in each group for which the reassessed grade exceeded the original grade of the same block. Pathological reassessment confirmed upgrading in 23 of 32 blocks (71.9%) flagged by FUSED-3D and 3 of 124 blocks (2.4%) not flagged by FUSED-3D. None of these three additional upgrades resulted in a higher patient-level GG. (c) Grade upgrading after recutting. Pathological reassessment confirmed upgrading in 9 of 13 patients (69.2%) and 26 of 156 blocks (16.7%). Block-level upgrading was assessed relative to the original grade of each block, whereas patient-level upgrading was assessed relative to the highest original GG across all blocks from each patient. Among the 99 blocks without tumor on the original whole-slide image (WSI), 5 were upgraded (5.1%), compared with 21 of 57 blocks with tumor on the original WSI (36.8%). (d) Comparison of grades at the block and patient levels. For each block, the rows show, from top to bottom, the historical diagnosis, the FUSED-3D prediction and the grade assigned on review of the new sections. The corresponding patient-level GGs are summarized on the right. Colors denote normal tissue or different GGs. Among blocks with histologically confirmed upgrading, black and gray dashed boxes denote histologically confirmed upgrades in blocks flagged by FUSED-3D and in unflagged blocks, respectively. Upward arrows and em dashes indicate upgraded and non-upgraded patients, respectively. (e) Representative case of 3D-guided targeted sectioning (P02-B01). The block had been assigned GG1 on the original WSI (Orig). FUSED-3D predicted GG2, which was confirmed on review of the new sections (Reass.). The inset shows the plane at the target depth of 120 μm, with a red arrow marking the corresponding high-grade lesion. (f) Additional examples of upgrading. The historical diagnosis of P03-B01 was negative for cancer, whereas the new sections confirmed GG4. P06-B01 was upgraded from GG2 to GG4, and P04-B01 from GG3 to GG4. In e and f, yellow and red outlines or masks indicate Gleason patterns 3 and 4 (GP3 and GP4), respectively. Scale bar, 500 μm.

We first re-embedded and recut the 32 blocks for which the GG predicted by FUSED-3D exceeded the original block-level GG (flagged blocks). The 3D lesion maps were used to guide sectioning at sites of suspected higher-grade disease. For comparison, we then re-embedded and recut the remaining 124 blocks, for which FUSED-3D predicted a GG at or below the original block grade (unflagged blocks). For blocks classified as normal, we sampled as close as possible to the plane with the largest tissue cross-section. For blocks predicted to contain tumor, we targeted the sectioning plane indicated by FUSED-3D. Relative to the original block grades, pathological reassessment confirmed upgrading in 23 of 32 flagged blocks (71.9%) and only 3 of 124 unflagged blocks (2.4%, Fig. 5b). Although both groups underwent recutting, upgrades remained concentrated in the flagged group, which comprised only 20.5% of all blocks and accounted for 88.5% of the upgrades confirmed across both rounds of sectioning (23 of 26). These findings indicate that FUSED-3D can identify blocks most likely to yield an upgrade on recutting.

Across both rounds of sectioning, pathological reassessment confirmed upgrading in 26 of 156 blocks (16.7%). When we considered the original and new sections together, the highest GG increased in 9 of 13 patients (69.2%, Fig. 5c). To assess the yield of recutting, we stratified all 156 blocks by tumor status on the original WSIs. Among the 57 blocks with tumor on the original WSIs, 21 (36.8%) were upgraded due to additional higher-grade components. Among the 99 blocks with no tumor on the original WSIs, review of the new sections revealed occult cancer in 5 (5.1%). These findings support prioritizing tumor-positive blocks for reassessment, particularly those initially assigned a low grade, and selectively reviewing tumor-negative blocks when occult cancer is suspected.

Figure 5d compares historical diagnoses, FUSED-3D predictions and reassessed grades, showing how histologically confirmed findings can change grades at both the block and patient levels. In 22 of the 23 flagged blocks with confirmed upgrading, the reassessed GG exceeded the highest GG originally assigned to any block from the same patient. In all three upgraded blocks in the unflagged group, the reassessed GG matched the patient’s highest original GG, leaving the number of patients with confirmed upgrading unchanged. Undergrading at the patient level may lead to underestimation of disease risk and affect subsequent decisions. In this cohort, FUSED-3D flagged every block for which the reassessed GG exceeded the patient’s highest original GG, highlighting its potential to reduce clinically consequential undergrading. The rate of patient-level upgrading should be interpreted in the context of this retrospective cohort, which was enriched for patients whose postoperative grade exceeded their original biopsy grade. For a complementary comparison, we analyzed 36 blocks from three randomly selected patients whose original WSIs showed no tumor. FUSED-3D classified all blocks as normal and predicted no upgrades. After re-embedding and recutting, pathological reassessment revealed no tumor in any of the 36 blocks (Extended Data Fig. 14). The concordant histological findings provide a reference for interpreting the higher upgrading rate in the enriched cohort.

Beyond these patient-level comparisons, representative cases illustrate how 3D lesion localization translates into verifiable histological findings. In P02-B01, the historical sections showed only GP3, and the block had been assigned GG1. FUSED-3D localized an additional higher-grade focus in the biopsy volume and predicted GG2. This location guided sectioning near the target depth of 120 μm, and reassessment of the new sections revealed the corresponding higher-grade component and confirmed the predicted upgrade to GG2 (Fig. 5e). Targeted reassessment also identified GG4 cancer in P03-B01, whose historical sections were negative for cancer. Two blocks with known cancer were upgraded to GG4, from GG2 in P06-B01 and from GG3 in P04-B01 (Fig. 5f).

Some predicted upgrades remained unconfirmed. For S01, FUSED-3D predicted patient-level GG3, and the grade remained GG2 after reassessment of the new sections (Fig. 5d). Targeted sectioning samples a limited number of planes, and whether these sections intersect the predicted lesion may depend on tissue deformation after FFPE re-embedding, orientation within the block and how closely the sections reach the target depth. Thus, high-grade components detected in the new sections provide direct histological evidence for upgrading. When upgrading remains unconfirmed, unsampled regions may still harbor high-grade lesions. The reported proportions reflect upgrades confirmed histologically in the new sections. Further sampling and pathological reassessment would be needed to determine whether unconfirmed predictions correspond to higher-grade components in unsampled regions.

In archived clinical biopsies, FUSED-3D guided targeted sectioning within a workflow compatible with routine pathological preparation and reassessment. By linking interpretable histological evidence to the corresponding locations in the 3D volume, this workflow offers a practical route to identifying potentially high-risk cases, guiding targeted reassessment and supporting patient-level grade reassessment.

## Discussion

FUSED-3D accomplishes efficient, comprehensive 3D pathological assessment with limited volumetric annotation. By transferring knowledge from 2D pathology models to comprehensive 3D assessment, spanning image patches to whole patients, and uncovering clinically verifiable lesions overlooked by conventional assessment, FUSED-3D establishes a practical framework for integrating unbiased volumetric analysis into clinical pathology workflows, facilitating complete lesion detection and more accurate patient-level diagnosis.

The performance of FUSED-3D highlights the value of adapting knowledge from large-scale 2D pathology data to volumetric learning. In the key cross-dimensional adaptation, SVFA integrates slice-level teacher features from multi-view slice sampling into volume-aware representations. By encoding slice orientation and relative depth and incorporating an auxiliary masked reconstruction task, SVFA preserves spatial relationships across slices. Its superior performance over mean pooling and Gate-ABMIL in ablation experiments suggests that explicitly modeling inter-slice spatial relationships benefits cross-dimensional knowledge transfer ^[58,68]^. The S-DSD design separates early representation alignment from subsequent lesion classification, reducing interference between these learning objectives. Incorporating unlabeled volumetric data further broadens morphological coverage, with S-DSD achieving the best performance among the distillation strategies evaluated. Together, these findings demonstrate that adapting 2D priors to the spatial context of 3D tissue, coupled with tailored distillation strategies, enables high model performance while substantially reducing reliance on costly 3D annotations.

At the patch level, FUSED-3D detects high-grade Gleason patterns with a low false-negative rate, supporting lesion localization and grading throughout whole specimens. Analysis of 59 complete 3D needle biopsy specimens revealed pronounced axial heterogeneity, with substantial inter-slice variation in lesion distribution and Gleason grading. Such heterogeneity exposes a fundamental limitation of conventional 2D assessment: diagnostic conclusions may depend on which part of the tissue is sampled. Consistent with this observation, FUSED-3D showed closer agreement with 3D-GT than simulated 2D sampling for both Gleason grading and tumor proportion estimation, while reducing misclassification under predefined clinical stratification criteria. By mapping patch-level predictions back into whole-sample coordinates, FUSED-3D generates interpretable 3D lesion maps that quantify spatial heterogeneity and provide pathologists with anatomical context for sample-level assessment.

The retrospective patient-level evaluation establishes a traceable link between volumetric lesion analysis and targeted pathological reassessment. TRICARE ^[47]^ uses section-level risk estimates to prioritize virtual sections for review. FUSED-3D generates whole-volume lesion maps to localize suspicious high-grade regions. These maps support rapid pathologist review of 3D data and guide targeted sectioning after FFPE re-embedding. Subsequent H&E examination enables pathologists to verify newly identified lesions and determine whether patient-level re-grading is warranted. This workflow connects computational predictions to established pathological verification, making the diagnostic process visible, actionable and independently assessable ^[69]^.

While previous studies have demonstrated the prognostic value of 3D tissue morphology for predicting postoperative recurrence ^[38]^, such prognostic association does not directly address whether additional lesions revealed by volumetric analysis warrant changes to an existing pathological diagnosis. FUSED-3D addresses this complementary question by linking localized high-grade lesions to targeted histological confirmation and patient-level grade reassessment. This distinction is clinically relevant because diagnostic undergrading may affect subsequent risk assessment and treatment decisions.

Although FUSED-3D achieved leading performance among the models evaluated, the retrospective patient cohort was relatively small, and patient selection for this cohort may limit the generalizability of the observed grade-upgrading findings to routine clinical populations. Larger, representative cohorts with systematic pathological reassessment are needed to establish the frequency and clinical significance of previously overlooked high-grade lesions. In addition, because validation primarily involved prostate needle biopsies processed using specific imaging and staining protocols, while two-center validation was conducted, robustness across multiple institutions, tissue preparation methods, and acquisition conditions remains to be established. Standardized volumetric annotation, targeted pathological reassessment, and diagnostic reporting are therefore important prerequisites for broader clinical adoption of 3D pathology ^[35,37,70,71]^. Finally, because cross-dimensional distillation relies on knowledge encoded by a pretrained 2D teacher, potential biases in the teacher model may also propagate to the 3D student ^[72]^.

For translation into routine practice, comprehensive analysis of large 3D volumes must also be computationally feasible. FUSED-3D trained a lightweight but knowledgeable 3D student for inference. Combined with spatially interpretable predictions and histologically verifiable lesion localization, this design provides a practical route toward computationally efficient 3D pathology. Prospective multicenter studies should evaluate FUSED-3D across representative patient populations and diverse tissue preparation and imaging protocols. Harmonized annotation, tissue targeting, and reporting procedures, together with assessments of diagnostic decision impact, turnaround time, and resource requirements, will be essential to establish its feasibility in routine pathology services. Longitudinal follow-up will further determine whether pathologically confirmed grade upgrading provides prognostic information for biochemical recurrence beyond conventional biopsy grading.

We envision that unceasing advances in 3D imaging and computational pathology will create increasing opportunity to move beyond selective two-dimensional sections toward volumetric assessment of tissue architecture and lesion heterogeneity. By transferring knowledge from large-scale 2D pathology data to data-efficient 3D learning, FUSED-3D provides a scalable and generalizable paradigm for overcoming the scarcity of annotated volumetric datasets and extending 3D pathological analysis to multiple diseases and clinical applications. Beyond improving lesion detection, this approach may open new avenues for refining established grading and risk stratification systems through spatially resolved assessment of lesion distribution and heterogeneity. By linking comprehensive volumetric analysis with clinically verifiable evidence, FUSED-3D paves the way for more reliable patient-level diagnosis and better-informed clinical decision-making.

## Methods

### Specimen sources and study cohorts

We obtained fresh prostate needle biopsy specimens primarily in collaboration with surgical departments at Tongji Hospital, Tongji Medical College, Huazhong University of Science and Technology. Our group collected 152 tissue samples from 53 patients for model development. We also used PCa_Bx_3Dpathology, the public 3D prostate needle biopsy dataset used in the TriPath study and available through The Cancer Imaging Archive (TCIA) ^[73]^. From this dataset, 14 biopsy specimens from 8 patients supplemented model development, and 59 specimens from 42 other patients provided the patch-level and sample-level test sets. The development and test cohorts comprised distinct patients. We used a separate intact, fresh prostate needle biopsy specimen collected by our group to visualize the 3D lesion distribution and illustrate model interpretability (Fig. 4).

In collaboration with the Institute of Pathology at Tongji Hospital, we assembled a retrospective evaluation cohort of 156 archived FFPE prostate needle biopsy blocks from 13 patients with tumor documented in the original biopsy pathology reports. The cohort included the corresponding reports. For a complementary WSI-negative control cohort, we included 36 archived FFPE prostate needle biopsy blocks from 3 patients with no tumor documented in their biopsy pathology reports. The blocks were used for 3D imaging, FUSED-3D analysis and subsequent targeted pathological reassessment. We used the original reports as the historical reference for comparing grade assignments. Patients whose blocks were used for model fine-tuning were distinct from those in all other experimental cohorts. GP5 was not observed in any tissue specimen or archived biopsy block included in the study.

### Tissue preparation

We processed freshly obtained prostate biopsy cores and FFPE blocks collected by our group to preserve prostatic glandular architecture while supporting 3D imaging and subsequent routine pathological review. Immediately after sampling, we immersed fresh cores in paraformaldehyde (PFA) fixative and stored them at 4 °C until further processing. We heated the FFPE blocks at 65 °C to soften the paraffin and then deparaffinized them in xylene at 60 °C for 24 h. The specimens were washed three times in absolute ethanol for 2 h per wash and then rehydrated sequentially in 70%, 50% and 30% ethanol and purified water for 3 h at each step. This gradual solvent exchange was intended to minimize tissue deformation and disruption of glandular architecture.

We fluorescently labeled intact tissues using a protocol designed to provide staining contrast while preserving the spatial organization of the glands. Both fresh and rehydrated, deparaffinized tissues were pretreated for 2 h in 50% tetrahydrofuran (THF, pH approximately 5). For amine-reactive fluorescent labeling, we incubated the tissues for 24 h in the same solution containing NHS-Alexa Fluor 637 (20 μg mL⁻¹) and replaced the staining solution every 12 h. We then washed the tissues three times in phosphate-buffered saline with Tween 20 (PBST) for 30 min per wash. To stain nucleic acids, we incubated the tissues for 24 h at 37 °C in the dark in PBST (pH 4.0) containing propidium iodide (PI, 1:50 dilution) and 100 mM NaCl. We then washed the tissues three times in PBST for 1 h per wash.

We cleared both tissue types by gradual solvent exchange to increase transparency while limiting changes in glandular contours and tissue morphology. The tissues were incubated sequentially in 30%, 50% and 70% 1,2-hexanediol for 3 h at each step, followed by overnight incubation in 90% 1,2-hexanediol. We then incubated the tissues in a mixture of 90% 1,2-hexanediol and 10% tert-butanol for 12 h, followed by 12 h in BBPN clearing medium. BBPN was composed of 75% (v/v) benzyl benzoate, 20% (v/v) polyethylene glycol methacrylate 500 (PEGMMA500, Sigma, 447943) and 5% (v/v) N-butyl diethanolamine. The cleared specimens were then used for fluorescence imaging.

After imaging, specimens could be re-embedded as FFPE blocks, sectioned and stained with routine hematoxylin and eosin (H&E). After 3D analysis, the same specimen could therefore be assessed for glandular morphology and undergo targeted pathological reassessment guided by 3D lesion localization (Extended Data Fig. 2).

### Oblique line scan fluorescence microscopy

We acquired 3D fluorescence images of all tissue specimens collected by our group using an oblique line scan (OLS) fluorescence microscope (Extended Data Fig. 15). After fluorescent labeling and optical clearing, we placed the specimens in glass-bottom imaging dishes and imaged them with a 20× objective with a numerical aperture (NA) of 0.45.

We collimated and expanded the fiber-delivered excitation light, shaped it with a cylindrical lens and directed it onto a single-axis galvanometric mirror. Relay optics imaged the mirror pivot onto the objective pupil. A lateral offset along the scan axis at the pupil directed the excitation beam at a calculated angle of 76.6° relative to the detection focal plane. The waist of the inclined light sheet lay in that plane, and the galvanometer swept the excitation line across it perpendicular to the line’s long axis.

The same objective collected the fluorescence. The signal passed through a dichroic mirror and was imaged by a tube lens onto a high-speed scientific complementary metal–oxide–semiconductor (sCMOS) camera with 6.5 μm sensor pixels. The line image lay parallel to the sensor rows. We synchronized the rolling shutter with the galvanometer scan so that the active rows tracked the line image, forming a virtual slit that suppressed out-of-focus fluorescence.

We used 561 and 637 nm laser excitation for the nuclear and cytoplasmic channels, respectively. We acquired optical sections at 1 μm intervals along the axial direction, yielding a dual-channel 3D fluorescence stack for each specimen.

### Image enhancement and virtual staining

We first downsampled the 3D prostate datasets laterally to an isotropic voxel spacing of 1 μm. This improved processing efficiency while retaining the spatial detail needed for Gleason grading and tumor proportion assessment, both of which rely primarily on morphology. We removed background signal with a rolling-ball algorithm and denoised the volumes with a Noise2Noise self-supervised network ^[74]^. These steps improved the contrast of diagnostically relevant structures in the virtually stained images, making nuclei, cytoplasm and their spatial relationships easier to discern. They also increased the resemblance to clinical WSIs and facilitated expert annotation. Each volume contained approximately 600 × 6,000 × 12,000 voxels.

We used an open-source virtual staining framework ^[29]^ to convert dual-channel fluorescence volumes into virtually stained H&E-like images. We represented each H&E-like volume as a stack of 2D sections, 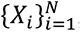, so that pathologists could review and annotate the images using a familiar workflow. Each section is represented by *X_i_* ∈ ℝ*^W^*^×*H*^, where *W* and *H* denote the image width and height, respectively. The volume has *N* depth planes.

### Annotation strategy and definition of ground truth

#### Expert annotation and construction of pseudo-3D masks

Four genitourinary pathologists independently annotated the volumetric datasets. Each pathologist reviewed tissue architecture in axial sections and selected sections for manual annotation based on changes in lesion morphology and distribution with depth. They delineated regions by Gleason pattern, typically every 10–100 frames (10–100 μm). We filled unannotated sections by nearest-neighbor interpolation along the axial direction, generating pseudo-3D region masks aligned with the image volumes. The pathologists visually reviewed the interpolated masks and corrected substantial errors by annotating additional intermediate sections and repeating the interpolation.

The four pathologists cross-reviewed their independent annotations and jointly examined and discussed regions of disagreement until they reached consensus. The resulting consensus pseudo-3D annotations served as the volumetric ground truth and provided quantitative supervision for 3D patch-based learning.

We implemented the annotation workflow in an in-house GUI (Extended Data Fig. 4). The interface supported section-by-section review, lesion delineation, real-time axial interpolation, visualization of the interpolated masks and recording of annotations. It also calculated section-level 2D Gleason scores and tumor proportion in real time. Once the entire volume had been annotated, the interface automatically summarized the sample-level 3D Gleason score and volumetric tumor proportion.

#### Definitions of 3D ground truth and the simulated 2D clinical diagnosis baseline

We graded specimens using the internationally recognized ISUP grade group system, which maps combinations of primary and secondary Gleason patterns directly to grade groups. The 3D ground truth applies the same grading standard to the specimen volume, with both grade and tumor proportion defined and calculated at the volume level. Tumor proportion measures the extent of tumor involvement and was calculated according to the dimensionality of the assessment. In 3D, we divided tumor volume by total specimen volume, using voxel counts to quantify both volumes. For grading, we divided the volume occupied by each Gleason pattern by the total cancer tissue volume.

For the simulated 2D clinical diagnosis baseline, we selected one axial section per specimen as the assessment plane, as indicated by dashed boxes in Fig. 3h and i. Our collaborating genitourinary pathologists confirmed that, in routine practice, FFPE blocks of prostate biopsy cores are sectioned inward from one surface of the block. Initial trimming sections generally show peripheral or incomplete tissue profiles. Diagnostic H&E sections are typically cut after trimming to a nearly complete tissue face close to the maximal cross-sectional area. To approximate this procedure, we selected the axial section showing a complete tissue cross-section in each specimen. The assessment relies on sparse 2D sampling of the tissue volume, even when deeper levels or serial sections are prepared as diagnostically indicated. We estimated tumor proportion in the simulated sections using the conventional length-based measure, which divides the longitudinal extent of tumor along the core by the core length in the selected section. For multifocal lesions, we measured tumor extent as the distance between the leftmost and rightmost tumor boundaries across all lesions, consistent with the conventional estimate used for the simulated 2D clinical diagnosis baseline.

### 3D patch generation and labeling

#### Patch extraction from tissue volumes

To standardize the inputs for model training and evaluation, we used threshold-based segmentation to remove the background and isolate tissue-containing regions. We then uniformly partitioned each annotated 3D pathology volume within these regions into fixed-size patches using a non-overlapping sliding window (Extended Data Fig. 16). Unless otherwise specified, each patch comprised 112 × 112 × 112 voxels with three red, green and blue (RGB) channels representing the H&E-like stain. These local volumetric units provided a common basis for applying the labeling rules, training the model and evaluating its performance.

The model development dataset comprised 67,589 3D patches, including 20,000 labeled and 47,589 unlabeled patches. The labeled set contained 16,000 patches from fresh prostate biopsy specimens collected by our group and 4,000 from the public PCa_Bx_3Dpathology dataset. We randomly split the labeled data at the patch level into training and validation sets at a 4:1 ratio. The unlabeled set contained 37,589 patches from fresh specimens collected by our group and 10,000 from the same public dataset. We used these patches for unlabeled distillation pretraining in S-DSD. Both labeled and unlabeled patches came from the model development cohort described above. The independent patch-level test set comprised 9,960 3D patches from the same specimens in the public dataset that were used for sample-level evaluation. The patients in the test and model development cohorts were distinct, and we excluded test data from both supervised training and unlabeled pretraining during model development.

To assess the effect of volumetric patch size on patch-level modeling, we constructed datasets of 224 × 224 × 224 and 56 × 56 × 56 voxel patches using the same extraction strategy and source cohorts as for the default 112 × 112 × 112 setting. Across patch sizes, the training and test sets came from the same respective source volumes, with class proportions and total voxel allocations kept as comparable as possible. The 224 × 224 × 224 setting included approximately 2,500 training patches and 1,250 test patches. The 56 × 56 × 56 setting included approximately 160,000 training patches and 80,000 test patches. Patches of 112 × 112 × 112 voxels gave the best overall performance in this ablation study (Extended Data Fig. 7).

#### Patch label assignment for three-class classification

We derived ground-truth labels for individual 3D patches from the regional contours delineated by the pathologists. For each patch, we counted voxels to calculate the volume fractions of annotated tissue components and assigned a label using the predefined rules (Extended Data Fig. 16). The three possible labels were *y_i_* ∈ {0, 1, 2} . We assigned *y_i_* = 0 when the combined volume fraction of normal tissue and GP < 3 was at least 95%, corresponding to a tumor proportion of ≤5%. When tumor proportion exceeded 5%, the label was determined by the dominant Gleason pattern, defined as the pattern occupying the largest fraction of the tumor volume within the patch. We assigned these patches *y_i_* = 1 for GP = 3 and *y_i_* = 2 for GP > 3.

This procedure defined three classes (Extended Data Fig. 16), comprising normal tissue or GP < 3, GP = 3 and GP > 3. The resulting labels provided a quantitative, reproducible basis for classification training and evaluation and remained aligned with clinical pathological grading.

### Overview of the FUSED-3D framework

FUSED-3D used 3D patches as inputs. From each 112 × 112 × 112 RGB patch, we sampled slices at uniform intervals along all three orthogonal axes (X, Y and Z), yielding a sequence of *K* = 3*N* 2D slices with *N* = 5 by default. For the control experiment (Extended Data Fig. 9), we replaced the default virtually stained H&E-like inputs with raw dual-channel fluorescence volumes and held the rest of the modeling pipeline fixed.

A frozen 2D pathology foundation model served as the teacher, encoding each slice to produce a slice feature sequence *F*_T_ ∈ ℝ*^K^* ^×^ *^D^*_T_, where *D*_T_ is the teacher’s output embedding dimension. SVFA aggregated *F*_T_ with structured positional encoding to obtain a volumetric teacher representation *z*_T_ ∈ ℝ*^D^* for cross-dimensional distillation. The 3D Swin Transformer student encoded the same patch to obtain a volumetric representation *z*_S_ ∈ ℝ*^D^* and a three-class prediction *ŷ*. We combined the distillation losses for soft labels and feature alignment with the supervised classification loss to encourage agreement between *z*_S_ and *z*_T_ in a shared embedding space and transfer priors learned from 2D data to 3D representations.

#### Multi-view slice sampling

To provide the 2D teacher with views of each 3D patch in its native input format, we sampled 2D slices uniformly along the three orthogonal axes (X, Y and Z). Sampling *N* slices per axis (*N* = 5 by default) yielded *K* = 3*N* slices per patch.

We arranged the slices in a fixed sequence to match the structured positional encoding of the aggregation module. By default, we interleaved the three views by depth in the order *Z*_1_, *Y*_1_, *X*_1_, *Z*_2_, *Y*_2_, *X*_2_, … , *Z_N_*, *Y_N_*, *X_N_*. The 2D teacher encoded each slice in this sequence to provide features for cross-dimensional aggregation and distillation. The following sections describe the aggregation mechanism and model architecture.

To select a sampling density, we varied the number of slices per axis under the three-view configuration and compared patch-level classification performance between FUSED-3D and the corresponding CONCH baseline (Extended Data Fig. 8). On the basis of this supplementary ablation, we set *N* = 5 by default, yielding *K* = 3*N* = 15 slices per patch.

#### Teacher model

A pretrained 2D pathology foundation model T served as the teacher, with its parameters frozen throughout training. The teacher encoded each slice in the multi-view sequence 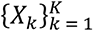 sampled from a 3D patch. We defined the feature representation for each slice *X_k_* as follows.

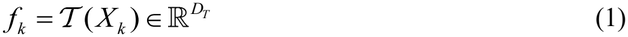

Encoding the slices yielded the teacher feature sequence *F*_T_ = {*f*_1_, … , *f*_K_} ∈ ℝ*^K^* ^×^ *^D^*_T_. The default teacher was CONCH, with an embedding dimension of *D*_T_ = 512. Compared with higher-dimensional representations, the 512-dimensional embeddings facilitated alignment with student features and the application of the distillation constraints. They also required smaller projection heads and provided a more compact alignment space, which may help reduce overfitting.

#### Slice-to-volume feature aggregator

SVFA combined the 2D teacher’s slice-level features into a volumetric representation for each 3D patch. Its input was the feature sequence *F*_T_ = {*f*_1_, … , *f*_K_} ∈ ℝ*^K^* ^×^ *^D^*_T_ from the *K* sampled slices, where *f_k_* ∈ ℝ*^D^_T_* is the feature vector of the kth slice. SVFA retained only the aggregated classification (CLS) token as the teacher’s volumetric representation.

To encode both the view and the depth of each slice, SVFA learned view embeddings *v*_view_ ∈ ℝ^3^ ^×^ *^D^_T_* for the three orthogonal views (X, Y and Z) and depth embeddings *v*_depth_ ∈ ℝ*^N^* ^×^ *^D^_T_* for the sampled depths. We added the sum of its view and depth embeddings to each slice token as a structured 3D positional encoding. A learnable CLS token with its own positional embedding was prepended to the sequence. A Transformer encoder then contextualized the position-encoded tokens, with *n*_head_ = 4 and *n*_layer_ = 2 by default. The encoded CLS token was the aggregated volumetric feature ℎ_T_ ∈ ℝ*^D^_T_* . To support cross-dimensional alignment, a nonlinear projection head *p*_T_(·) mapped ℎ_T_ to a shared *D*-dimensional distillation space, with *D* = 512 by default. The resulting teacher representation also served as soft labels for distillation.

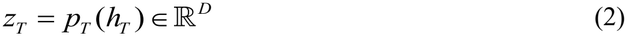

We trained SVFA with two objectives to improve the discriminative ability and robustness of its aggregated representations. For CLS-token classification, a classification head mapped the volumetric feature ℎ_T_ to three-class logits, or unnormalized prediction scores, *s* ∈ ℝ^3^. Given the ground-truth label *y* ∈ C = {0, 1, 2} of the corresponding 3D patch, we calculated the classification loss using standard cross-entropy.

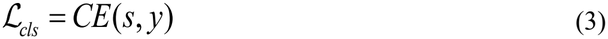

Here, CE(·,·) denotes cross-entropy on logits and class labels. For logits *s* and label *y*, this is equivalent to −log[softmax(*s*)]_*y*_.

The second objective, masked feature reconstruction, encouraged robust, context-aware slice aggregation. We randomly selected positions ℳ ⊂ {1, … , *K*} from the input sequence *F*_T_ using a predefined masking ratio (mask_ratio = 0.7 by default). At these positions, a learnable mask token replaced the input tokens before the sequence entered the Transformer encoder. A reconstruction head used the encoder’s contextualized non-CLS tokens to predict the original slice-level features. We evaluated reconstruction error at the masked positions only, using mean squared error (MSE).

With *f̂_k_* ∈ ℝ*^D^_T_* denoting the reconstructed feature of the kth slice token, the reconstruction loss was calculated as follows.

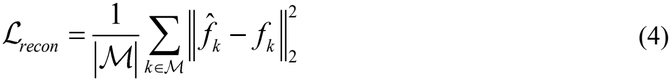

The total SVFA training loss was the weighted sum of the two objectives.

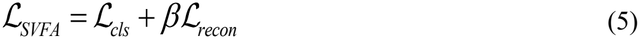

The weighting coefficient was *β* = 1.0 by default. Before distillation, we trained SVFA separately on the same labeled training subset used to train the corresponding student. We then froze SVFA during distillation to provide stable volumetric teacher representations. During SVFA inference and knowledge distillation, we disabled masking so that the Transformer encoder aggregated the complete slice feature sequence to obtain the CLS embedding *h*_T_, which was projected to *z*_T_.

To assess the contributions of each SVFA component, we compared four variants with different combinations of random masking, masked feature reconstruction and 3D positional encoding against the complete SVFA configuration (Extended Data Fig. 10a). We also varied the masking ratio from 0.1 to 0.9 in increments of 0.2 (Extended Data Fig. 10b). For each configuration, we evaluated the SVFA teacher (the frozen CONCH encoder combined with SVFA) and the corresponding 3D student. We trained each 3D student using DSD to ensure that it used the same labeled training data as its SVFA teacher.

#### Student model

For three-class classification, the student used a 3D Swin Transformer backbone adapted from MONAI’s SwinUNETR implementation ^[75]^. The student received a single 3D patch *X* ∈ ℝ^112^ ^×^ ^112^ ^×^ ^112^ ^×^ ^3^ with three RGB channels representing the H&E-like stain.

The default backbone used hierarchical window-based self-attention, with a patch embedding size of 2 × 2 × 2 and an attention window of 4 × 4 × 4. Its input and output embedding dimensions were *C* = 24 and *D*_S_ = 384, respectively. The backbone comprised four hierarchical stages, with depths of (2, 2, 2, 2) and attention head counts of (3, 6, 12, 24), respectively.

Given a 3D patch *X*, the backbone produced a feature map at its final stage. We used 3D adaptive global average pooling to convert this map into the student’s volumetric feature vector.

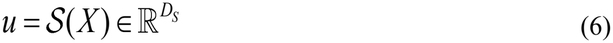

To align teacher and student features, we used a nonlinear projection function *p*_S_(·) to map *u* to the shared distillation space, yielding the final student representation.

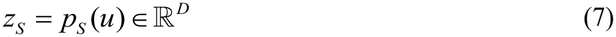

For classification, a multilayer perceptron mapped the pooled feature vector *u* to three-class logits *ŷ* ∈ ℝ^3^. A softmax function converted the logits to class probabilities. The student’s forward pass returned both the distillation representation and the classification output (*z*_S_, *ŷ*).

### Cross-dimensional distillation and training strategies

#### Supervision and loss formulation

We combined task supervision with cross-dimensional consistency supervision (CCS). For task supervision, we used three-class hard labels derived from pathologist annotations to supervise the student’s classification output *ŷ*. This yielded the following hard-label loss.

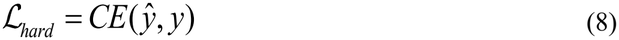

CCS used the teacher representation *z*_T_ as soft labels for feature-level supervision of the student representation *z*_S_. The first of its two complementary components was a temperature-scaled Kullback–Leibler (KL) divergence, which aligned distributions derived from the teacher and student representations.

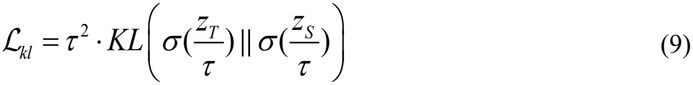

Here, *σ* denotes the softmax function, and the temperature was set to *τ* = 4 by default. The second component aligned the representations in Euclidean space using MSE.

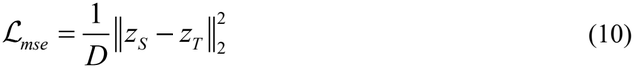

In optional ablation settings, we also considered a cosine consistency term to further align the directions of the representations.

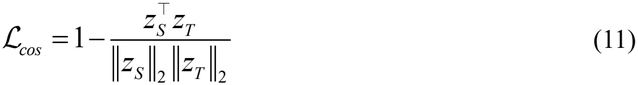

We defined the soft-label loss as the weighted sum of these terms.

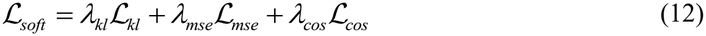

The default weights were *λ_kl_* = *λ_mse_* = 1 and *λ_cos_* = 0. We defined the final loss as follows.

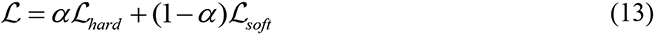

where *α* controls the relative weighting of hard-label and soft-label supervision.

#### Training strategies and implementation details

Before training, we normalized input intensities by dividing by 255. We randomly split the labeled model development data at the patch level into training and validation sets at a 4:1 ratio. We used AdamW with a weight decay of 2 × 10^−3^ and cosine learning-rate annealing. The initial learning rate was 1 × 10^−4^ , with *T*_max_ = 20 and *η*_min_ = 1 × 10^−7^ . The batch size was 16 unless otherwise specified.

We used the same loss definitions to compare three training strategies that differed in the schedule for *α* across stages and in their use of the training data.

1. **Basic parallel distillation (BPD).** We jointly applied hard-label and distillation supervision from the start of training, with a fixed weight of *α* = 0.1 . This schedule optimized classification boundaries and cross-dimensional representation alignment jointly throughout training.
2. **Decoupled sequential distillation (DSD).** We used two stages to separate representation alignment from task discrimination. By setting *α* = 0 in the first stage, we applied distillation supervision alone for 100 epochs by default. In the second stage, we added hard-label supervision to stabilize the classification boundaries, with *α* set to 0.1.
3. **Semi-supervised decoupled sequential distillation (S-DSD).** We combined pretraining and joint supervision in a two-stage schedule. For pretraining, we used both labeled training data and unlabeled data with *α* = 0, applying CCS alone to establish stable cross-dimensional alignment. This stage typically lasted 100 epochs, by which point the soft-label loss had largely stabilized. In the second stage, we set *α* to 0.1 and used only labeled training data with the BPD supervision scheme, combining task supervision with CCS. We stopped this stage when validation accuracy failed to exceed its previous best for 15 consecutive epochs.

We selected the final model based on validation performance within the model development dataset. All hyperparameters were set using development data and fixed before evaluation on the independent test set. We used the test set only to evaluate performance, with all model parameters and hyperparameters held fixed.

#### Model fine-tuning for archived FFPE blocks

To adapt FUSED-3D to the imaging characteristics of archived FFPE blocks, we initialized it with the best-performing model trained and selected on fresh tissue data. We then fine-tuned the model on a limited amount of data from comparable FFPE blocks. These data came from patients distinct from those in all other experimental cohorts. During fine-tuning, we used only FFPE-block data, applied BPD and updated all model parameters. All other training hyperparameters were carried over from the settings above. We used the fine-tuned model for 3D pathology analysis of the retrospective evaluation cohort.

### Evaluation metrics and statistical methods

#### Internal five-fold cross-validation

To assess internal stability at the patch level and assess the consistency of comparisons across experimental settings, we used the same five-fold cross-validation scheme for the 20,000 labeled 3D patches in the model development dataset. We randomly split the patches into five equally sized, non-overlapping subsets of 4,000 patches each. In each fold, we used one subset for validation and the remaining four subsets (16,000 patches) for training. Within each comparison, all models used the same hyperparameters and optimization settings, with early stopping. The fold result was the highest validation macro-averaged one-versus-rest (OvR) AUC observed during training.

We used this scheme in three analyses. For FUSED-3D, we averaged the class-specific AUC, recall, specificity, precision and F1 score across folds (Extended Data Fig. 5). We reported fold-specific macro-averaged AUCs for the backbone-matched comparisons (Extended Data Fig. 6) and for the ablations of aggregation modules and distillation strategies (Extended Data Fig. 11). For subsequent experiments and analyses, we selected a single best-performing model from cross-validation as the final model and used its predictions to report the main test-set results.

#### Patch-level evaluation metrics

Each 3D patch had a ground-truth label *y_i_* ∈ C = {0, 1, 2}. The model returned three logits (unnormalized prediction scores, one per class), *ŷ_i_* = [*ŷ_i_*_,0_, *ŷ_i_*_,1_, *ŷ_i_*_,2_]. The index of the largest logit defined the predicted class.

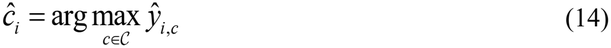

The rows and columns of the confusion matrix corresponded to ground-truth and predicted labels, respectively. Entry M_*ij*_ counted patches of ground-truth class *i* predicted as class *j* . We calculated overall accuracy as follows.

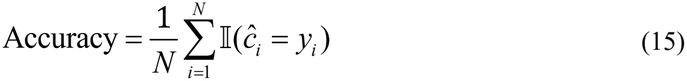

Here, *N* is the number of evaluated patches and I(·) is the indicator function, which equals 1 when its argument is true and 0 otherwise. We reported class-specific OvR and macro-averaged precision, recall (sensitivity), specificity and F1 score. For each class *k* ∈ {0, 1, 2}, we treated class *k* as positive and all other classes as negative. We defined true positives (*TP_k_*), false positives (*FP_k_*), false negatives (*FN_k_*) and true negatives (*TN_k_*) as follows.

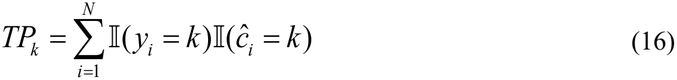

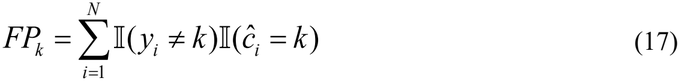

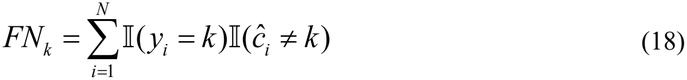

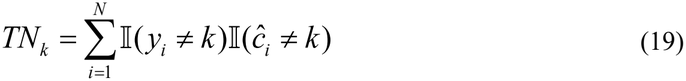

The corresponding class-specific OvR metrics were

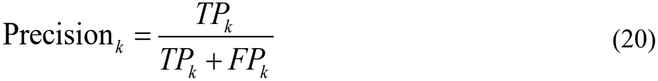

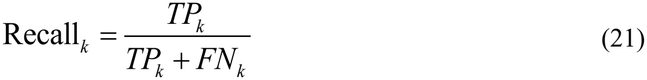

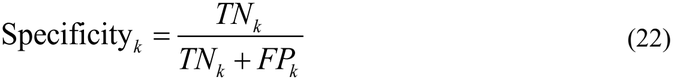

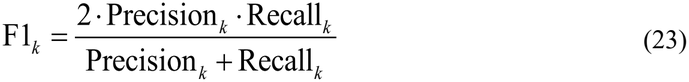

We calculated each macro-averaged metric as the arithmetic mean of the corresponding values across the three classes.

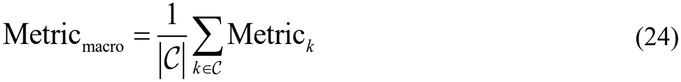

We calculated receiver operating characteristic (ROC) curves and AUCs using the OvR approach. For each class *k*, we used binary labels 𝕀(*y_i_* = *k*) and class scores *p̂_i,k_* to construct the ROC curve and calculate AUC_*k*_. We defined the macro-averaged AUC as follows.

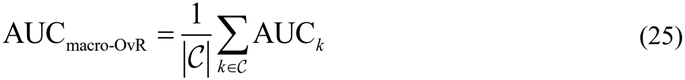

#### Statistical significance testing and confidence intervals

We used stratified paired bootstrap resampling to compare macro-averaged OvR AUC between FUSED-3D and the baselines. We resampled test-set 3D patches with replacement while preserving the original class distribution. In each replicate, we calculated the macro-averaged AUC for all methods on the same resampled test set to maintain pairing. The number of bootstrap replicates was *B* = 100,000.

Using the percentile bootstrap method, we took the 2.5th and 97.5th percentiles of the bootstrap distribution as the lower and upper bounds of the 95% confidence interval (CI) for macro-averaged AUC.

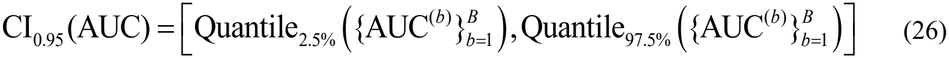

Here, *Quantile_q_* denotes the quantile at cumulative probability *q*. We calculated two-sided P values from the empirical distribution of paired differences. For a comparison between FUSED-3D and another method *m*, let 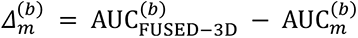. We calculated the two-sided P value as follows.

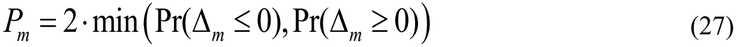

where Pr denotes probability.

We applied the Holm–Bonferroni correction to control the family-wise error rate (FWER) across multiple comparisons, including those between FUSED-3D and several 2D and 3D baselines. We considered differences statistically significant at an adjusted P < 0.05.

We compared paired sample-level metrics, including tumor proportion estimation errors, using two-sided Wilcoxon signed-rank tests with Holm–Bonferroni correction for multiple comparisons. For sample-level F1 scores, we used a two-sided paired t-test.

After correction for multiple comparisons, we denoted statistical significance with asterisks (**** P < 0.0001, *** P < 0.001, ** P < 0.01 and * P < 0.05). We labeled all other comparisons n.s. (not statistically significant). We performed all statistical analyses using custom scripts written in Python 3.11.

#### Patch-to-sample mapping

To generate interpretable 3D lesion maps and sample-level quantitative summaries, we mapped each patch prediction to its location in specimen coordinates. Voxel-wise voting and spatial consistency constraints yielded 3D label volumes for the three classes (normal tissue or GP < 3, GP = 3 and GP > 3) and the volume fraction of each Gleason pattern. Voting, spatial smoothing and region growing refined the initial 3D distributions of Gleason patterns and reduced the influence of isolated prediction errors.

We performed dense inference throughout the specimen using a sliding window with a stride of p = 56 voxels, half the patch edge length. Each voxel could therefore fall within up to eight neighboring patches and receive up to eight predictions at different crop offsets. We combined these overlapping predictions by voxel-wise voting to reduce misclassification due to window placement and improve spatial continuity.

Let *Ω* denote the specimen volume domain. For each patch *i* with spatial support *Ω_i_* ⊂ *Ω*, the model predicted a class *ĉ_i_* ∈ C = {0,1,2}. We calculated a voxel-wise vote count volume *V_k_* for each of the three classes *k* ∈ C, with the total vote count given by *V_Σ_* = *V*_0_ + *V*_1_ + *V*_2_. The class-specific vote count at voxel x was calculated as follows.

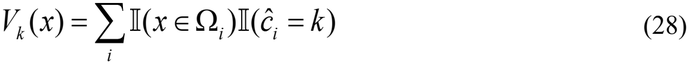

We used the following rules to convert the vote count volumes into an initial voxel label map.

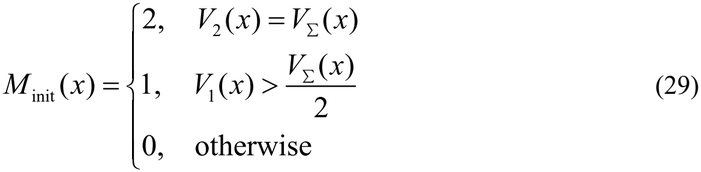

After obtaining *M*_init_(*x*), we partitioned the specimen into non-overlapping voxel blocks with an edge length of p = 56 voxels, equal to the sliding-window stride. Let *b* index a block and *Ω_b_* denote its set of voxels. We aggregated the voxel labels *M*_init_(*x*) into a block label map *B*(·) and performed mode pooling on the block grid over a 3 × 3 × 3 neighborhood. For each central block *b*, we counted occurrences of each class among the 27 blocks in N_27_(*b*) and assigned the most frequent class to the central block. We resolved ties in favor of the higher-grade class.

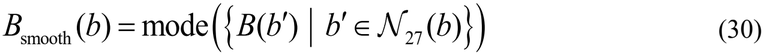

We used vote-guided seeded region growing to connect locally contiguous lesions and reduce fragmentation due to crop offsets. Blocks with *B*_smooth_(*b*) ∈ {1,2}, corresponding to GP = 3 and GP > 3, respectively, served as the initial seeds. We iteratively examined the 6-connected neighborhood N_6_(*b*) around each seed block. For each candidate block *b*^′^ , we summed the original voxel-wise votes over a local 2 × 2 × 2 block region. At interior locations, this region comprised the candidate block and its neighbors in the negative coordinate directions. The class-specific and total vote counts were *V_k_*(*b*′) and *V_Σ_*(*b*′), respectively. For the current growth class *g* ∈ {1,2}, we assigned the candidate to class *g* when it met the following criterion.

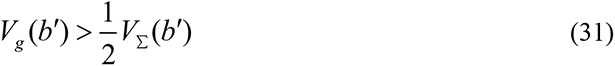

We relabeled qualifying candidates as class *g* and added them to the seed set using the following update.

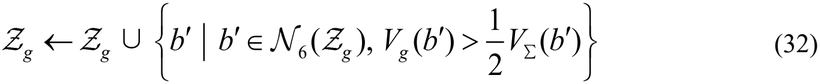

Here, Z_*g*_ is the seed set for class *g*, and N_6_(Z_*g*_) is the set of 6-connected neighboring candidate blocks outside Z_*g*_. We repeated the updates until Z_*g*_ stopped changing. We grew the two lesion classes independently and assigned any overlapping blocks to the higher-grade class.

#### Sample-level statistical analysis

We evaluated sample-level outputs from patch-to-sample mapping against the expert-derived 3D ground truth (3D-GT). We assessed agreement in ISUP grade group assignment, error in 3D tumor proportion estimates and accuracy of three-category stratification by tumor proportion. The low-, intermediate- and high-risk categories corresponded to tumor proportions of <10%, 10–50% and >50%, respectively. As a supplementary algorithmic comparison of FUSED-3D with FUSED-Base, we also calculated sample-level F1 scores for three-class patch classification.

We assigned sample-level grades using the five-tier WHO/ISUP grade group system (GG1–GG5) ^[51,76]^ and also reported conventional Gleason scores. Under prostate needle biopsy reporting criteria, the primary pattern was the most prevalent pattern in the cancer tissue, and the secondary pattern was the highest-grade pattern among the remaining patterns. The sum of the two pattern grades gave the Gleason score. We included higher-grade components regardless of their proportion and excluded lower-grade components occupying <5% of the cancer tissue. If no other pattern qualified, we counted the primary pattern grade twice ^[70,77]^. We normalized pattern proportions to the cancer tissue, calculating them by volume for 3D data and by length for the simulated 2D sections. Gleason scores of ≤6, 3 + 4 = 7, 4 + 3 = 7, 8 and 9–10 corresponded to GG1, GG2, GG3, GG4 and GG5, respectively. For the grade agreement analysis (Fig. 3j), we grouped GG4 and GG5 as GG ≥ 4 in both 3D-GT and the output of each method before calculating agreement.

Tumor proportion routinely informs clinical risk assessment and management decisions. For example, several active surveillance eligibility criteria use core involvement thresholds such as ≤50% ^[62]^. We evaluated all methods on the same specimens and used paired comparisons to quantify differences between the models and the simulated 2D clinical diagnosis baseline. For accuracy comparisons, we recorded whether each specimen’s GG and risk category were correctly assigned. For continuous tumor proportion estimates, we assessed which method yielded the smaller absolute error for each specimen. In addition to these metrics, we used sample-level F1 scores to compare FUSED-3D with FUSED-Base and quantify overall agreement between the three-class patch predictions within each specimen and the expert-derived ground truth (Extended Data Fig. 13).

To quantify axial heterogeneity within each specimen, we calculated GG and tumor proportion for each section along the axial sequence. We measured GG heterogeneity as the number of distinct GG categories across evaluable sections and classified specimens with more than one distinct GG as showing multilevel axial GG heterogeneity. We measured tumor proportion heterogeneity as the range between the maximum and minimum section-level tumor proportions across evaluable sections. We classified ranges exceeding 40 percentage points as high axial tumor proportion heterogeneity.

#### 3D-guided FFPE re-embedding, targeted sectioning and pathological reassessment

For each FFPE block in the retrospective evaluation cohort, we compared the grade predicted by FUSED-3D with the corresponding historical pathological diagnosis. We performed targeted pathological reassessment on blocks whose predicted grades exceeded their historical grades. For comparison, we also re-embedded and recut the remaining blocks without predicted upgrading. For blocks classified as normal by FUSED-3D, we sampled as close as possible to the plane with the largest tissue cross-section. For blocks predicted to contain tumor, we targeted the plane indicated by FUSED-3D.

After 3D fluorescence imaging, we recorded the orientation of each selected specimen in the glass-bottom dish, including the direction of the long axis, the position of each end and the reference surface in contact with the glass. We transferred the tissue from the dish to processing cassettes, then re-embedded it after medium exchange, dehydration, clearing and paraffin infiltration. To reproduce the recorded orientation, we placed the tissue surface that had touched the glass against the base of the paraffin embedding mold. We aligned the long axis and sectioning plane as closely as possible with the original imaging orientation. This alignment was used to relate axial positions in the 3D images to the depths of subsequent histological sections.

For FUSED-3D-guided targeted sectioning, we used the axial position of the lesion in the 3D images to calculate its distance from the reference sectioning plane. We estimated how many microtome cuts were needed to reach the lesion, using the actual section thickness and allowing for tissue deformation. After accounting for tissue lost during initial block trimming, we used this estimate to guide serial sectioning near the target depth. After routine H&E staining, pathologists reviewed the new sections, assessed tissue morphology and assigned Gleason patterns and grade groups to verify the lesions identified in the 3D images and their grades. They compared the findings with the corresponding historical pathology records to determine whether histological upgrading had occurred in each block.

#### Definitions of block-level and patient-level grade upgrading

We assessed upgrading at the block and patient levels. At the block level, the historical pathological diagnosis for the same block served as the baseline. We defined model-predicted upgrading as a FUSED-3D-predicted GG above the historical grade. Histologically confirmed upgrading required pathologists to assign a higher GG to the new 3D-guided sections than the historical GG of that block. For these comparisons, a tumor-negative diagnosis was ranked below GG1. Accordingly, the detection of cancer in a previously tumor-negative block was considered block-level upgrading. We recorded model-predicted and histologically confirmed upgrading separately.

The highest GG across a patient’s blocks determined the patient-level grade. We defined the historical patient-level GG as the maximum historical grade across all blocks. The reassessed patient-level GG was the maximum of all historical block grades and the grades assigned at pathological review of the new sections. We classified a patient as upgraded if the reassessed patient-level GG exceeded the historical patient-level GG.

We calculated the block-level upgrading proportion as the number of blocks with histologically confirmed upgrading divided by the total number of blocks in each analysis. We calculated this proportion separately for flagged and unflagged blocks (Fig. 5b), as well as for the entire cohort and subgroups defined by tumor status on the original WSIs (Fig. 5c). At the patient level, we divided the number of patients with confirmed upgrading by the total number of included patients.

### Model interpretability

To visualize the basis for sample-level predictions across the intact biopsy (Fig. 4c), we generated two spatial outputs in 3D. We mapped voxel-block or patch masks back to the original coordinates to reconstruct the predicted sample-level lesion distribution and generated 3D Grad-CAM attribution heatmaps from the student model. We aligned both outputs with the expert-annotated volumetric masks and visualized them together in the same coordinate system. The code repository provides implementation details and key parameters for 3D Grad-CAM.

For 3D Grad-CAM, we selected a high-level layer near the end of the student backbone. We used the normalization layer of the final Transformer block in the last stage as the attribution layer and recorded its forward activations and backward gradients. It produced a 3D feature grid of shape (*B*, *D_p_*, *H_p_*, *W_p_*, 192), which we rearranged to (*B*, 192, *D_p_*, *H_p_*, *W_p_*), where *B* is the batch size. For the default 112 × 112 × 112 voxel input, *D_p_* = *H_p_* = *W_p_* = 7.

Here, (*P_D_*, *P_H_*, *P_W_*) denote the input patch dimensions. We defined the Grad-CAM target score as *s* = *ŷ*_1_ + *ŷ*__2 − *ŷ*_0_, where *ŷ*_0_, *ŷ*_1_ and *ŷ*_2_ are the logits for normal tissue or GP < 3, GP = 3 and GP > 3, respectively. To obtain the channel weights, we spatially averaged the gradients of this score with respect to the activations at the attribution layer.

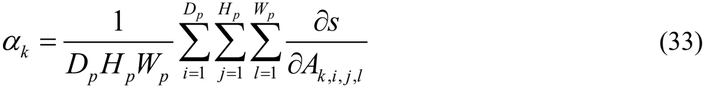

We applied a rectified linear unit (ReLU) to the weighted sum to obtain the 3D Grad-CAM for the patch.

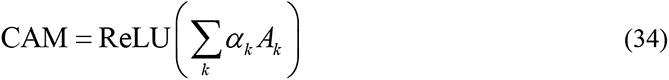

Here, *A_k_* ∈ ℝ^*D_p_*×*H_p_*×*W_p_*^ is the 3D activation map of channel *k* at the target layer. We normalized the patch-level class activation map (CAM) to [0, 1] and used trilinear interpolation to upsample it to the input voxel grid of size (*P_D_*, *P_H_*, *P_W_*).

To generate a global 3D attribution heatmap, we applied sliding-window inference throughout the specimen. The window matched the input patch size, with a stride of half the patch edge length (50% overlap). With this overlap, a voxel could fall within multiple neighboring patches and receive multiple CAM responses. To limit background interference, we skipped patches with a high proportion of background voxels. At each window position, we used 3D Gaussian weighting to fuse the patch-level CAM into the global heatmap and suppress stitching artifacts at window boundaries. We accumulated the weighted CAMs in the heatmap and the corresponding Gaussian weight maps in a separate normalization volume. We then divided the accumulated heatmap by the normalization volume voxel by voxel and rescaled the global attribution values to [0, 1].

We rendered the global 3D Grad-CAM heatmaps using the JET colormap and overlaid them on the corresponding virtually stained H&E-like images. The clinician-annotated masks, model-predicted masks and 3D Grad-CAM heatmaps were rendered in the same spatial coordinates with identical viewing parameters. These views allowed visual verification of lesion colocalization and interpretation of the spatial distribution of the model’s responses.

### Computational hardware and software

We performed computations on a workstation running Microsoft Windows 11 Pro with an AMD CPU (approximately 4.3 GHz) and 128 GB of system memory. For training, we used two NVIDIA GeForce RTX 5090 GPUs with 32 GB of memory each and NVIDIA driver version 572.47. We implemented the deep learning models in Python 3.11.14 with PyTorch 2.9.0+cu128, CUDA 12.8 and cuDNN 9.1.002. We used MONAI 1.5.1 to build and train the 3D models.

We used CONCH as the default 2D teacher. We obtained the pretrained weights from the Mahmood Lab release on Hugging Face (MahmoodLab/conch) and extracted features using the official GitHub implementation (mahmoodlab/CONCH). For data processing, statistical analysis and visualization, we also used NumPy (2.4.1), SciPy (1.16.3), pandas (2.3.3), scikit-learn (1.8.0),

Matplotlib (3.10.8), opencv-python (4.12.0), Pillow (12.0.0) and timm (1.0.24).

## Ethics approval

The use of human prostate needle biopsy specimens (fresh cores and archived FFPE blocks) and associated pathology data was approved by the Ethics Committee for clinical trials at Tongji Hospital, Tongji Medical College, Huazhong University of Science and Technology (approval nos. TJ-IRB202408020 and TJ-IRB202510090). The committee waived the requirement for informed consent. The study complied with patient privacy and confidentiality requirements.

## Data availability

The data supporting the findings of this study are subject to access restrictions under a data use agreement and are therefore not publicly available. Eligible researchers may request access to these data from the corresponding author. Access is subject to approval and to the terms of the agreement.

## Acknowledgements

We acknowledge The Cancer Imaging Archive (TCIA) for providing access to the public datasets (https://doi.org/10.7937/44MA-GX21) ^[73]^. We thank Wuhan Smartview Biotechnology Co., Ltd. for helping us build the OLS microscope. This work was supported by the National Natural Science Foundation of China (Grant Nos. T2225014, 22534002), the National Key Research and Development Program of China (Grant Nos. 2025YFF1500201, 2023ZD0519900), the Key Research and Development Project of Hubei Province (Grant Nos. 2024BCB011 and 2024BCB112), the Joint Fund for Innovation and Development of the Natural Science Foundation of Hubei Province (Grant No. 2026AFC0111), and the Natural Science Foundation of Hubei Province (Grant No. 2026AFB579).

## Author contributions

P.F., G.W. and H.X. conceived and coordinated the project. W.S. and M.S. designed the FUSED-3D framework and computational pathology workflow. W.S. and Yanchen Liu implemented and trained the 3D pathology models, conducted the ablation experiments and statistical analyses, and produced the visualizations. S.M., Ying Liu, M.Z., X.C. and F.Z. performed tissue clearing, fluorescent labeling and 3D light-sheet imaging. M.S. and X.L. performed data preprocessing, virtual staining, image enhancement and quality control. D.K., X.W., D.C., Y.X. and X.L. performed pathology review, 3D annotation and pathological assessment. D.K., Yuchao Lu, Z.H., Yun Liu, Y.R., Y.D. and H.X. contributed to clinical specimen collection. W.S., M.S., D.K., D.L., B.L., C.Z., Y.H., J.W., H.X., G.W. and P.F. discussed the study and wrote the manuscript. All authors reviewed and approved the final manuscript.

## Additional information

The corresponding author, Peng Fei, will respond to requests for further information and fulfill requests for resources and reagents.

## Author information

Wentian Si, Minglu Sun, Dong Kuang and Fang Zhao contributed equally to this work.

---

**Extended Data Figure 1.**
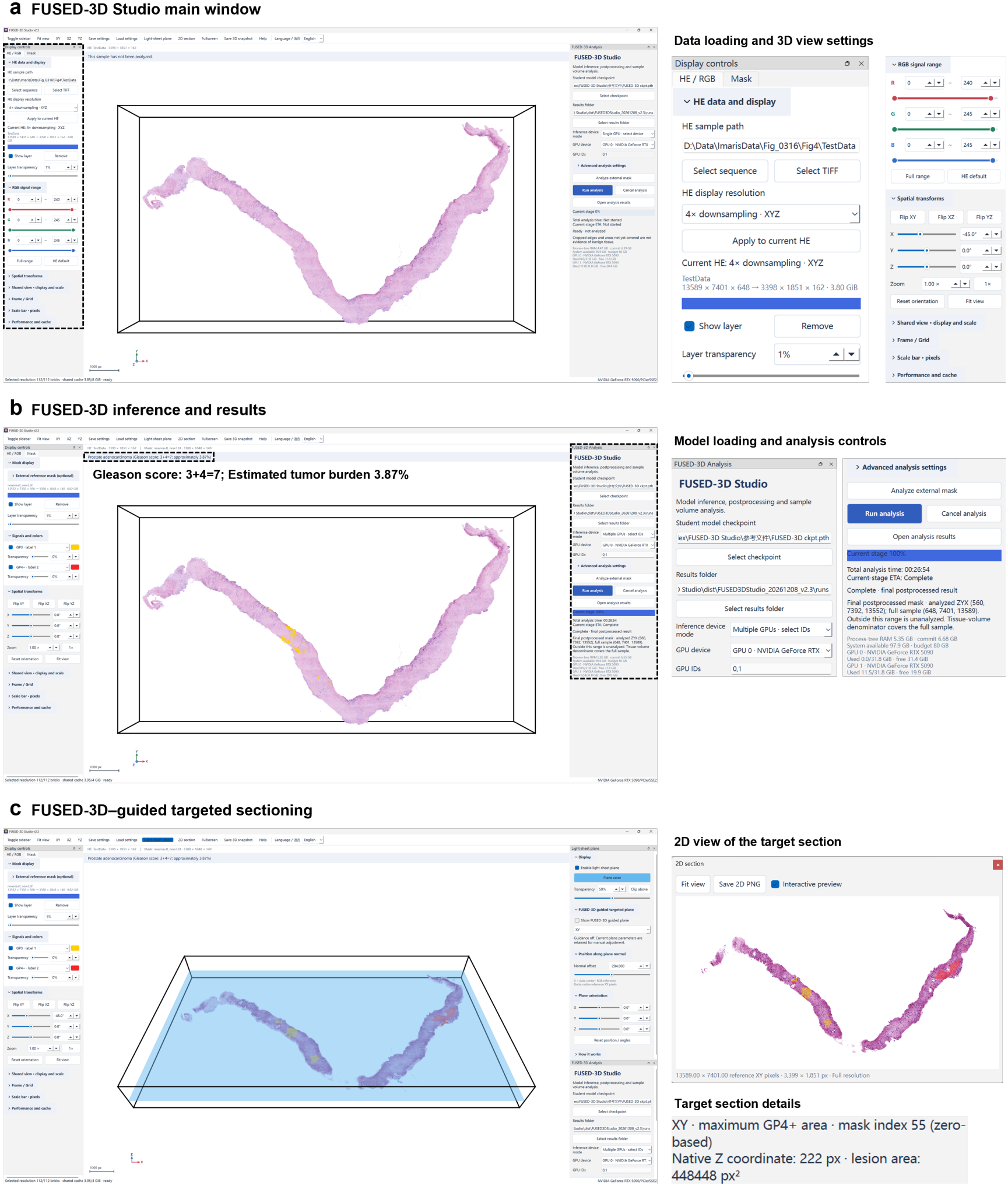
FUSED-3D Studio interface and workflow. (a) Main window for data loading and 3D visualization. (b) Interface for running model inference and reviewing analysis results. (c) Targeted sectioning with FUSED-3D, showing the target plane in 3D and the corresponding 2D section.

**Extended Data Figure 2.**
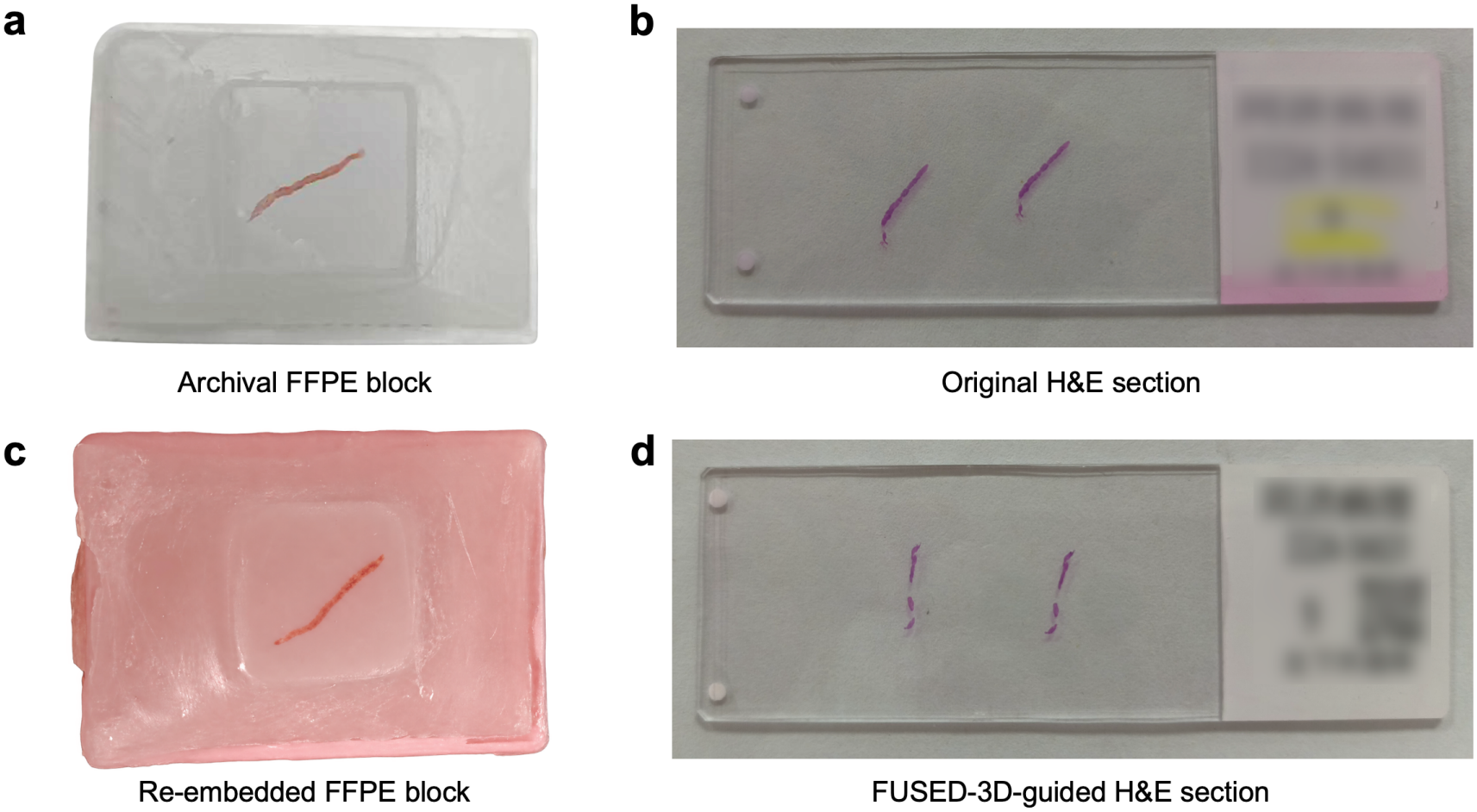
A representative archived biopsy specimen before and after FUSED-3D processing and targeted sectioning. (a) Archived formalin-fixed paraffin-embedded (FFPE) block from the retrospective evaluation cohort. (b) Original histological section from the same block, stained with hematoxylin and eosin (H&E). (c) The specimen after deparaffinization, fluorescent labeling, optical clearing, 3D imaging and FFPE re-embedding. (d) H&E-stained section at the site of the newly identified lesions, cut at a depth guided by FUSED-3D.

**Extended Data Figure 3.**
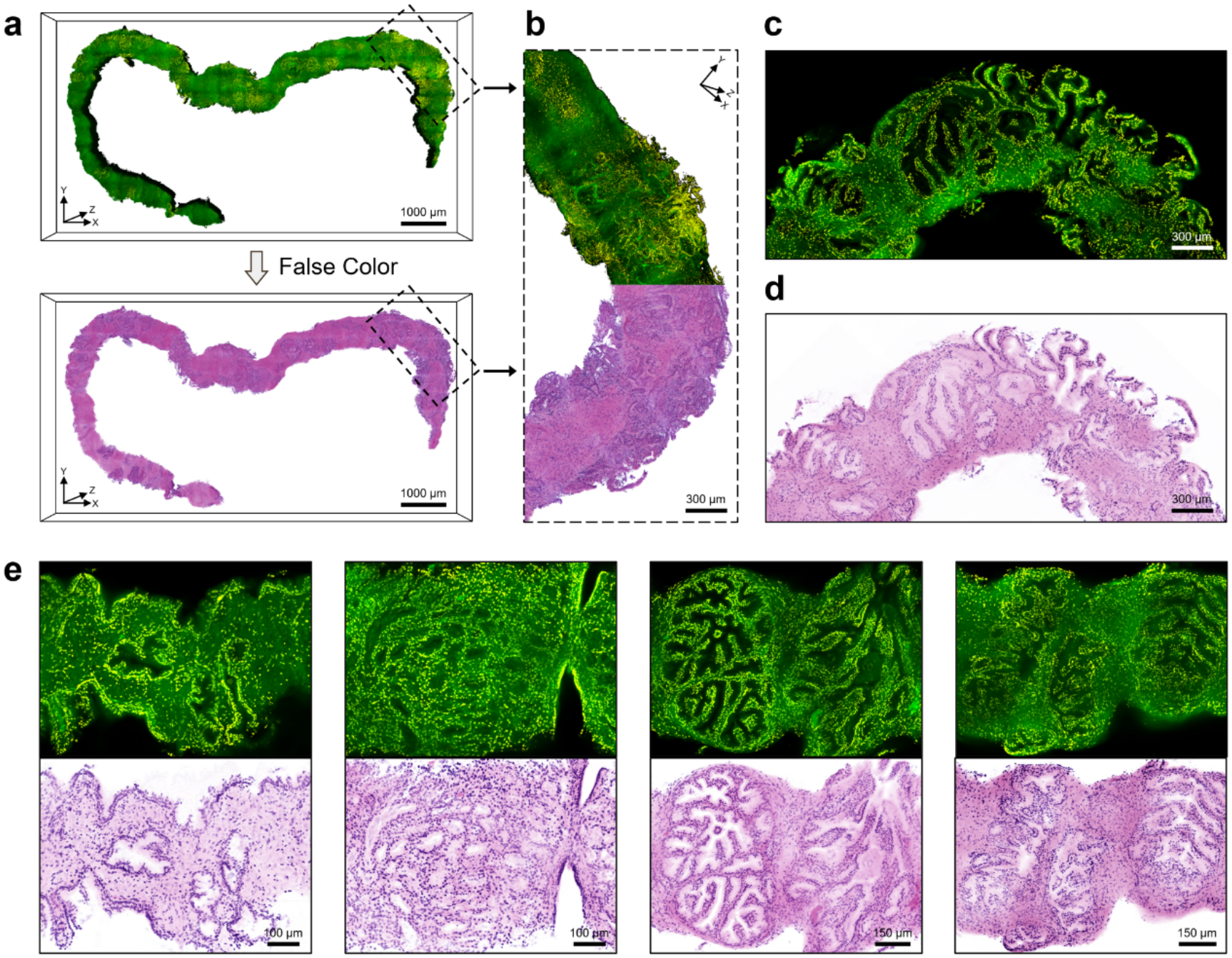
Virtual staining of 3D fluorescence histopathology volumes. Virtual staining converts raw dual-channel fluorescence images into hematoxylin and eosin (H&E)-like images. (a) 3D renderings of a representative prostate biopsy core before (top) and after (bottom) virtual staining. Scale bars, 1,000 μm. (b) Enlarged 3D views of the region of interest (ROI) marked in a, shown in fluorescence (top) and after virtual staining (bottom). Scale bars, 300 μm. (c, d) Representative 2D sections through the ROI in b, shown as fluorescence images (c) and corresponding virtually stained H&E-like images (d). Scale bars, 300 μm. (e) Additional paired 2D views of representative glandular structures in fluorescence (top) and after virtual staining (bottom). Scale bars, 100, 100, 150 and 150 μm, respectively. These paired views show that virtual staining preserves tissue architecture, including key histopathological structures visible in the original fluorescence images.

**Extended Data Figure 4.**
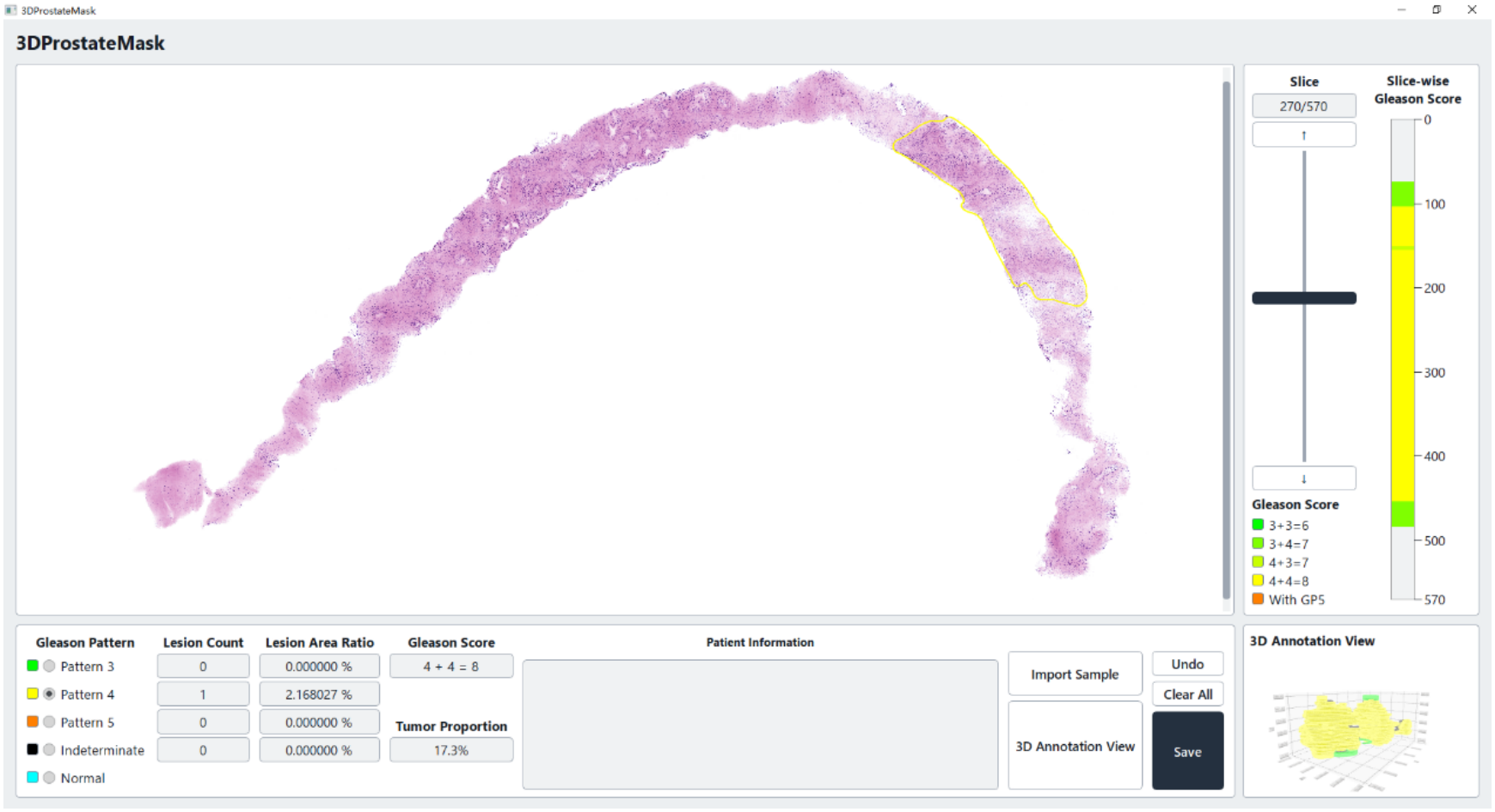
In-house graphical user interface for expert annotation of 3D pathology data. The software allows pathologists to interactively review virtually stained biopsy volumes section by section, delineate lesion boundaries by Gleason pattern and inspect the annotations in a synchronized 3D display. The interface automatically calculates the section-level 2D Gleason score and tumor proportion for the current frame and interpolates unannotated frames from sparse axial annotations. Once the entire volume has been annotated, the interface automatically reports the specimen’s 3D Gleason score and volumetric tumor proportion.

**Extended Data Figure 5.**
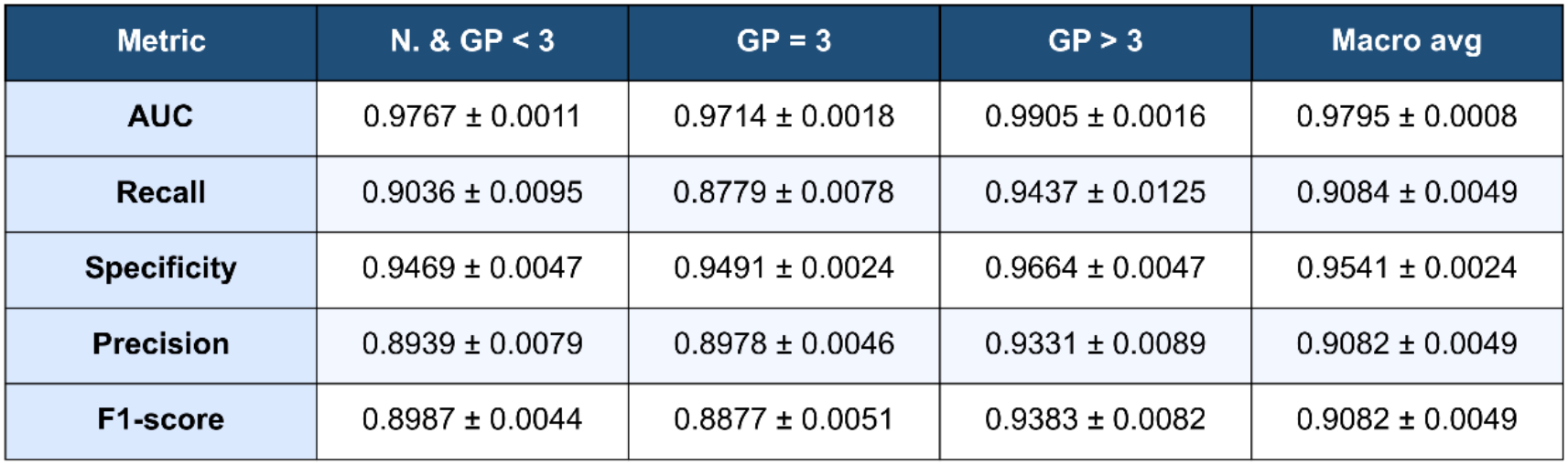
Five-fold cross-validation on the internal 3D patch dataset. We randomly partitioned the internal dataset of 20,000 3D patches into five folds of 4,000 patches each. In each iteration, we used one fold (4,000 patches) for validation and the remaining four (16,000 patches) for training. For each fold, we applied early stopping and recorded the highest macro-averaged area under the receiver operating characteristic curve (AUC) on the validation set. The table reports one-versus-rest (OvR) AUC, recall, specificity, precision and F1 score for the combined normal tissue and GP < 3 class and for the GP = 3 and GP > 3 classes (GP, Gleason pattern). Values are mean ± s.d. across the five folds. “Macro avg” denotes the unweighted mean across the three classes. See also Fig. 3c.

**Extended Data Figure 6.**
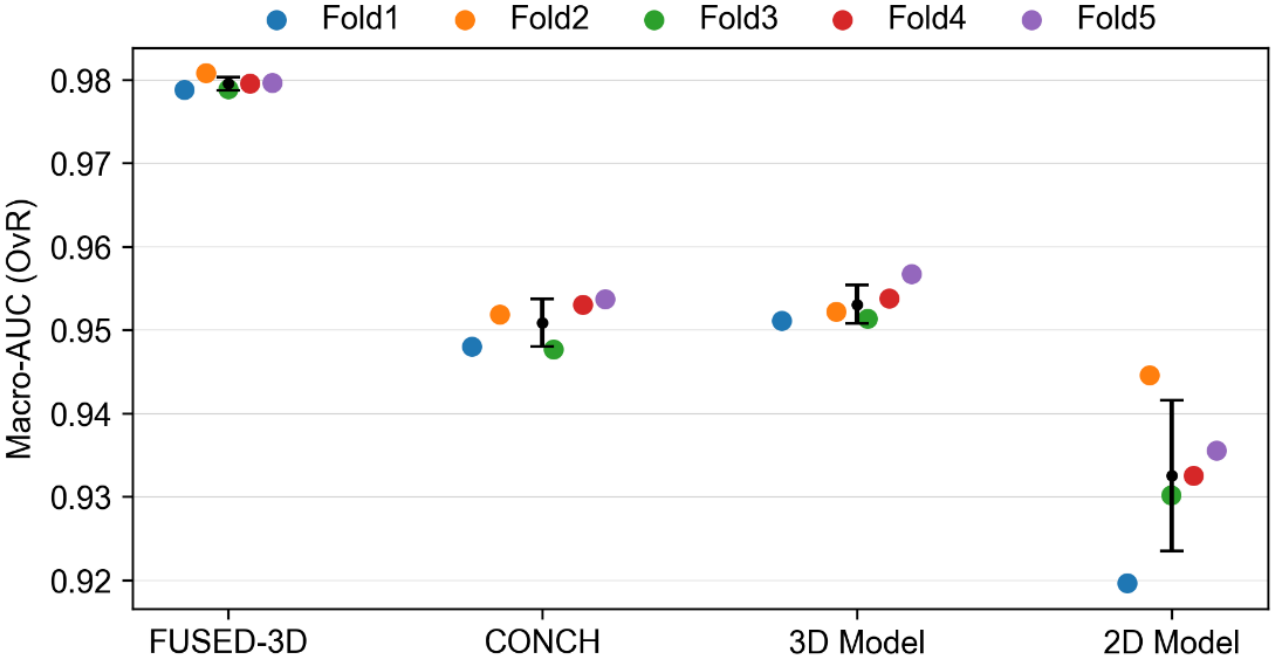
Five-fold cross-validation of Swin Transformer baselines. We randomly partitioned the internal dataset of 20,000 3D patches into five folds of 4,000 patches each. In each iteration, we used one fold for validation and the remaining four for training. For each fold, we applied early stopping and recorded the highest macro-averaged one-versus-rest (OvR) area under the receiver operating characteristic curve (AUC) reached on the validation set during training. Colored points indicate macro-averaged AUCs for individual folds (1–5). Black markers and error bars show mean ± s.d. across the five folds. See also Fig. 3d.

**Extended Data Figure 7.**
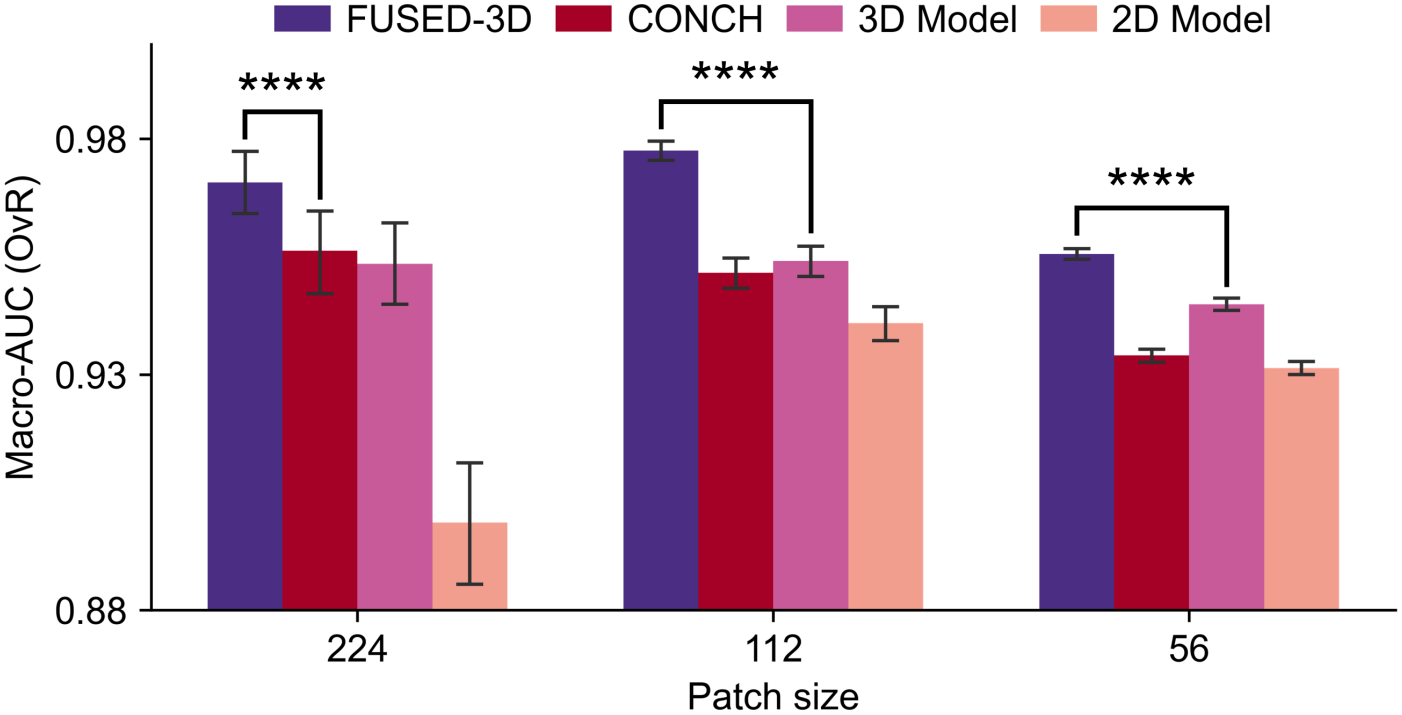
Effect of 3D patch size on patch-level classification. Using the Swin Transformer model family, which performed best overall in Fig. 3d, we evaluated patches measuring 224 × 224 × 224, 112 × 112 × 112 or 56 × 56 × 56 voxels. Patches of 112 × 112 × 112 voxels performed best overall, suggesting that this size offered the most favorable balance of local tissue morphology and volumetric context among the sizes tested. Data are mean macro-averaged one-versus-rest (OvR) areas under the receiver operating characteristic curve (AUCs). Error bars show 95% confidence intervals (CIs) estimated using the bootstrap procedure described in Methods. We assessed statistical significance using two-sided paired bootstrap tests with Holm–Bonferroni correction (**** P < 0.0001).

**Extended Data Figure 8.**
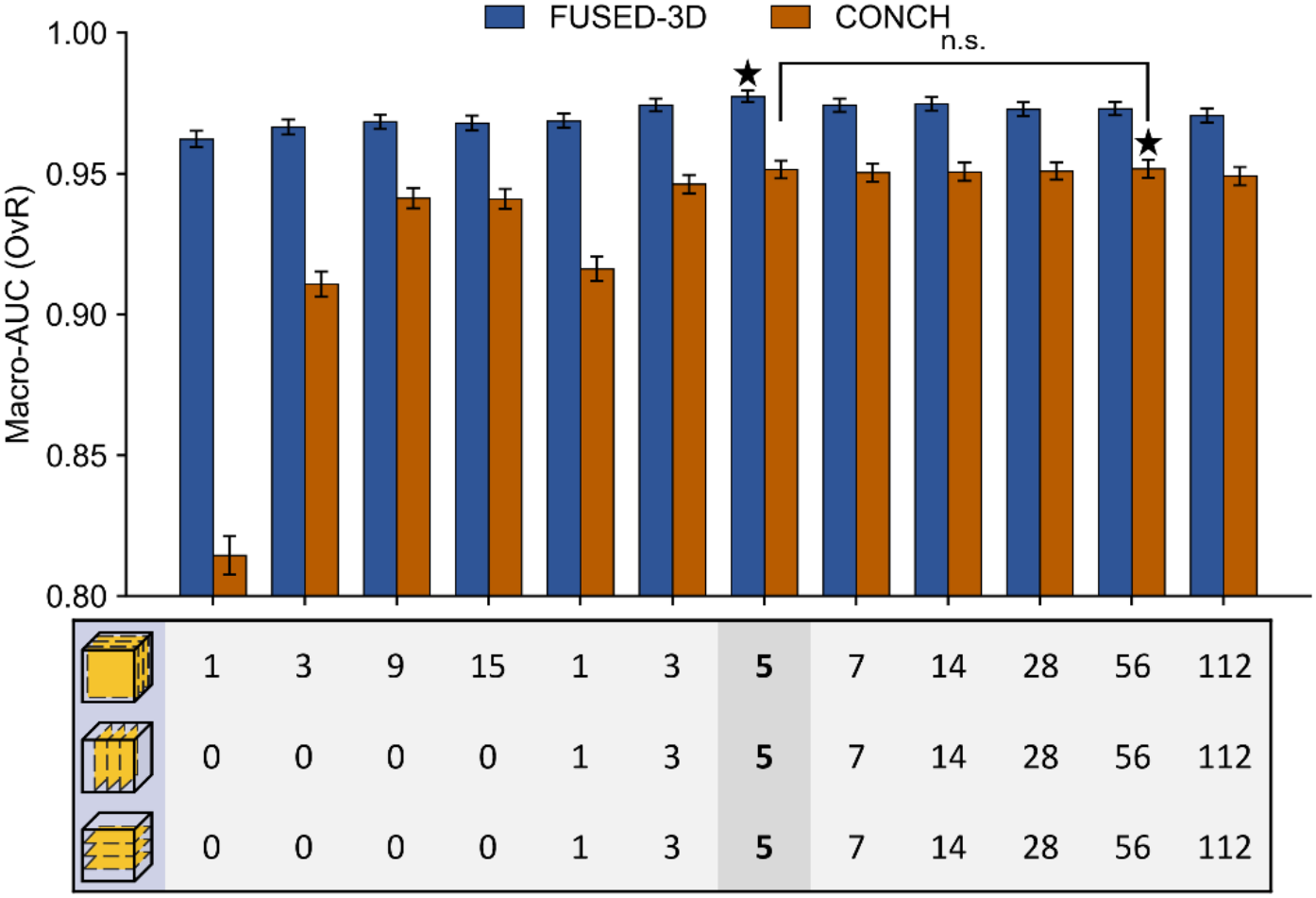
Effect of slice sampling density on patch-level classification. We compared FUSED-3D with the corresponding CONCH baseline across slice sampling densities. The first four groups used 1, 3, 9 or 15 slices along a single axis. The remaining groups used three-view sampling with N slices per axis and K = 3N slices in total. CONCH generally improved as more slices were sampled, with limited gains at higher densities. CONCH reached its highest area under the receiver operating characteristic curve (AUC) at 56 slices per axis (168 in total), with a nonsignificant difference relative to five slices per axis (n.s.). FUSED-3D achieved its highest AUC at five slices per axis (15 in total), with a slight decline at higher sampling densities. Stars mark the highest AUC for each method. These results suggest that excessive slice sampling introduces substantial redundancy, which may make the aggregated teacher features less informative for FUSED-3D and reduce computational efficiency. We therefore used five slices per axis by default. Data are mean macro-averaged one-versus-rest (OvR) AUCs. Error bars show 95% confidence intervals estimated using the bootstrap procedure described in Methods.

**Extended Data Figure 9.**
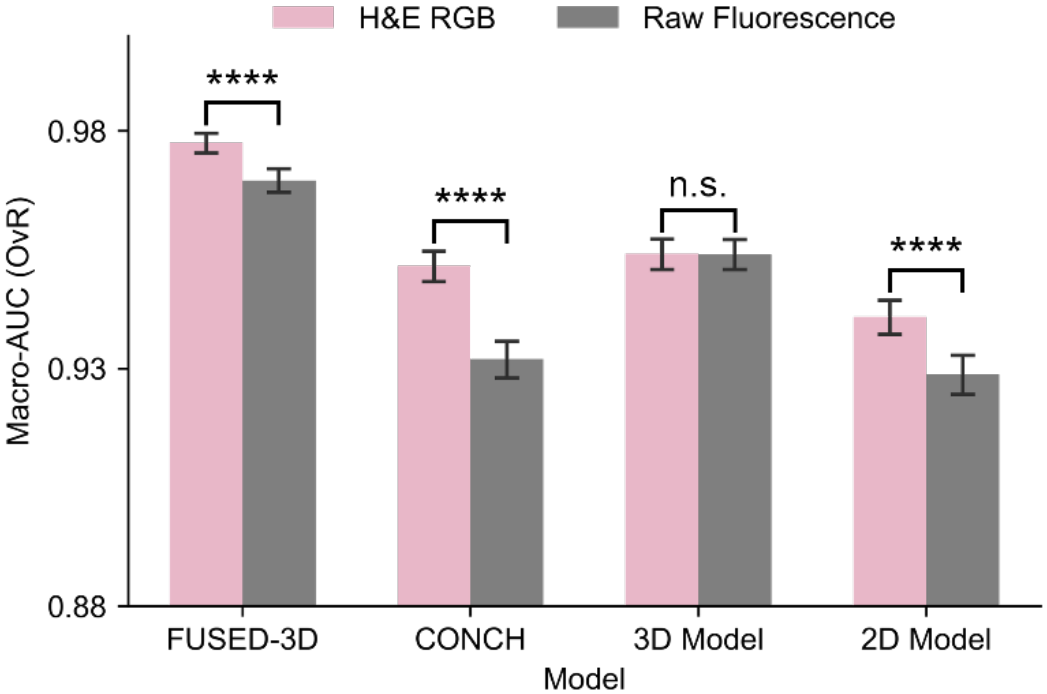
Performance with virtually stained hematoxylin and eosin (H&E)-like and fluorescence inputs. We evaluated FUSED-3D, CONCH and the non-distilled 3D and slice-wise 2D baselines on virtually stained H&E-like RGB images and raw dual-channel fluorescence images. CONCH showed the largest area under the receiver operating characteristic curve (AUC) decrease on fluorescence images, consistent with its H&E pretraining domain. FUSED-3D achieved the highest AUC for both inputs. Its smaller decrease may reflect the ability of task-supervised volumetric learning to partly offset sensitivity inherited through distillation. The non-distilled 3D baseline, trained directly on volumes with task labels alone, changed little between inputs. The decline for the slice-wise 2D baseline may reflect greater reliance on modality-dependent appearance cues because slice-wise encoding limits access to cross-slice context. Data are mean macro-averaged one-versus-rest (OvR) AUCs. Error bars show 95% bootstrap confidence intervals (Methods). We assessed statistical significance using two-sided paired bootstrap tests with Holm–Bonferroni correction (**** P < 0.0001). n.s., not significant.

**Extended Data Figure 10.**
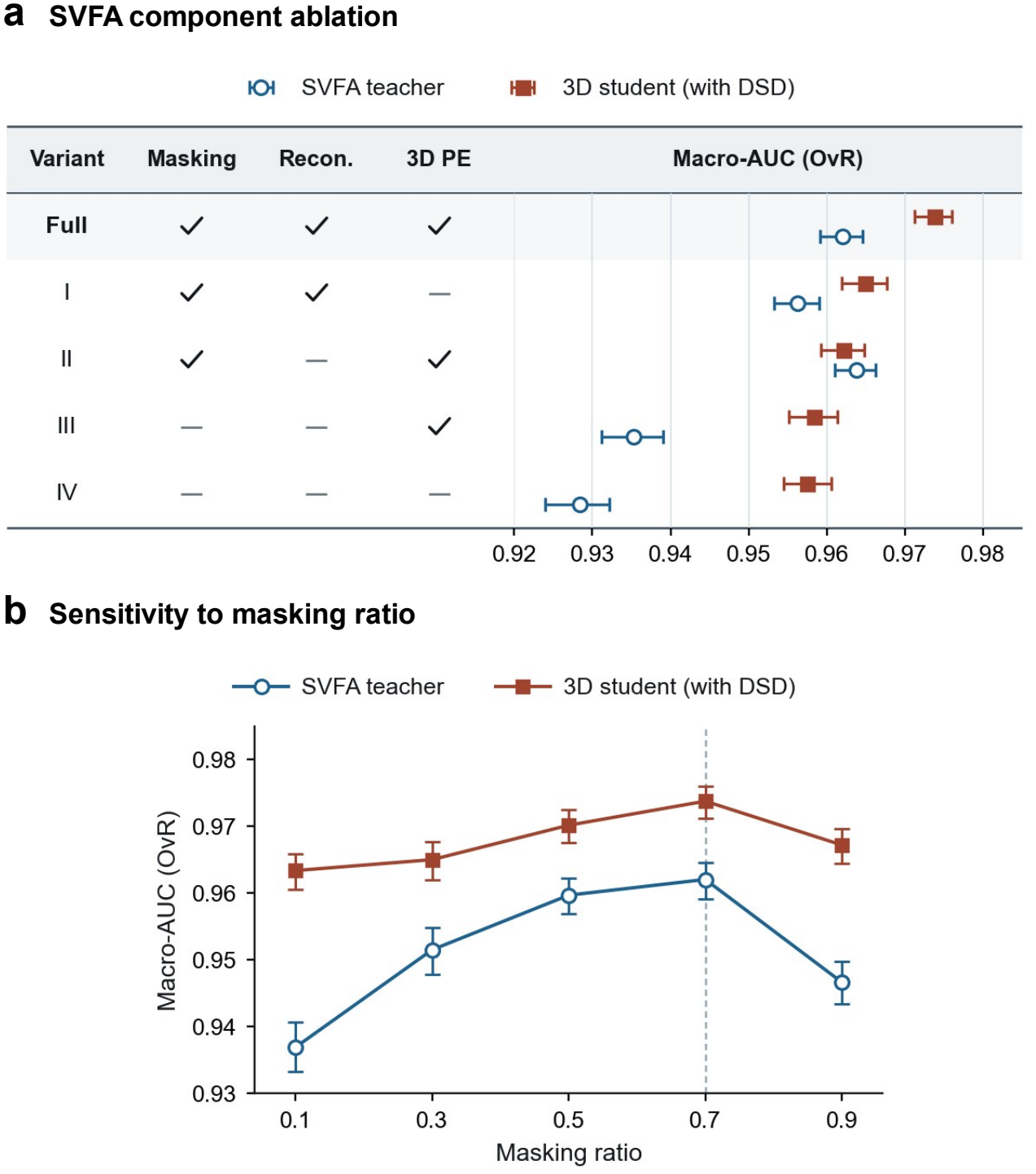
Ablation of slice-to-volume feature aggregator (SVFA) components and sensitivity to the masking ratio. The SVFA teacher combines a frozen CONCH encoder with SVFA for 3D patch classification. The corresponding 3D students were trained using decoupled sequential distillation (DSD) to ensure that each used the same labeled training data as its SVFA teacher. (a) Ablation of random masking, masked feature reconstruction and 3D positional encoding. The SVFA teacher performed best without masked feature reconstruction (variant II), whereas the 3D student performed best with the complete SVFA configuration. Optimizing SVFA solely for classification may favor high-level class-specific semantics at the expense of spatial context across slices, limiting the transferability of the resulting features. (b) Effect of varying the masking ratio on teacher and student performance. Both models achieved peak performance at a masking ratio of 0.7. Data are macro-averaged one-versus-rest (OvR) areas under the receiver operating characteristic curve (AUCs). Error bars show 95% confidence intervals estimated using the bootstrap procedure described in Methods.

**Extended Data Figure 11.**
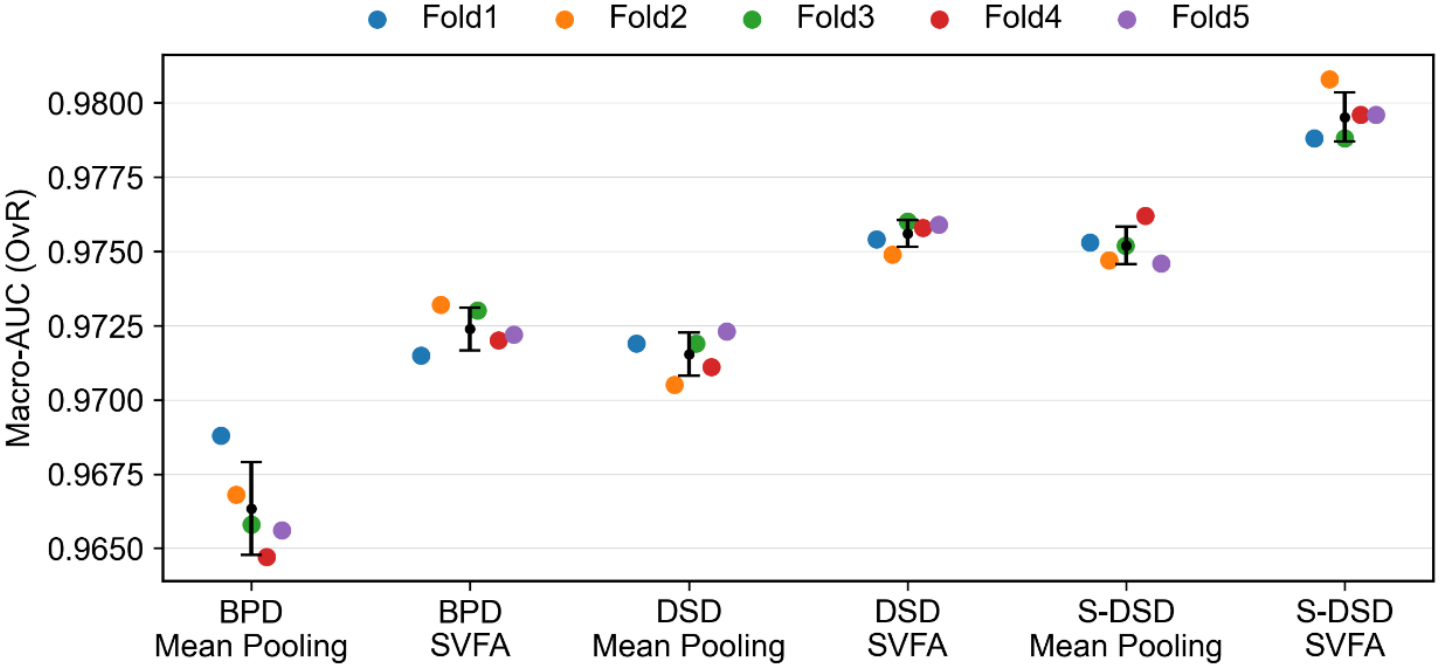
Five-fold cross-validation of feature aggregation modules and distillation strategies. We randomly partitioned the internal dataset of 20,000 3D patches into five folds of 4,000 patches each. In each iteration, we used one fold for validation and the remaining four for training. We evaluated six configurations from Fig. 3g. The slice-to-volume feature aggregator (SVFA) and mean pooling were each paired with basic parallel distillation (BPD), decoupled sequential distillation (DSD) and semi-supervised decoupled sequential distillation (S-DSD). For each fold, we applied early stopping and recorded the highest macro-averaged one-versus-rest (OvR) area under the receiver operating characteristic curve (AUC) reached on the validation set during training. Colored points indicate macro-averaged AUCs for individual folds (1–5). Black markers and error bars show mean ± s.d. across the five folds.

**Extended Data Figure 12.**
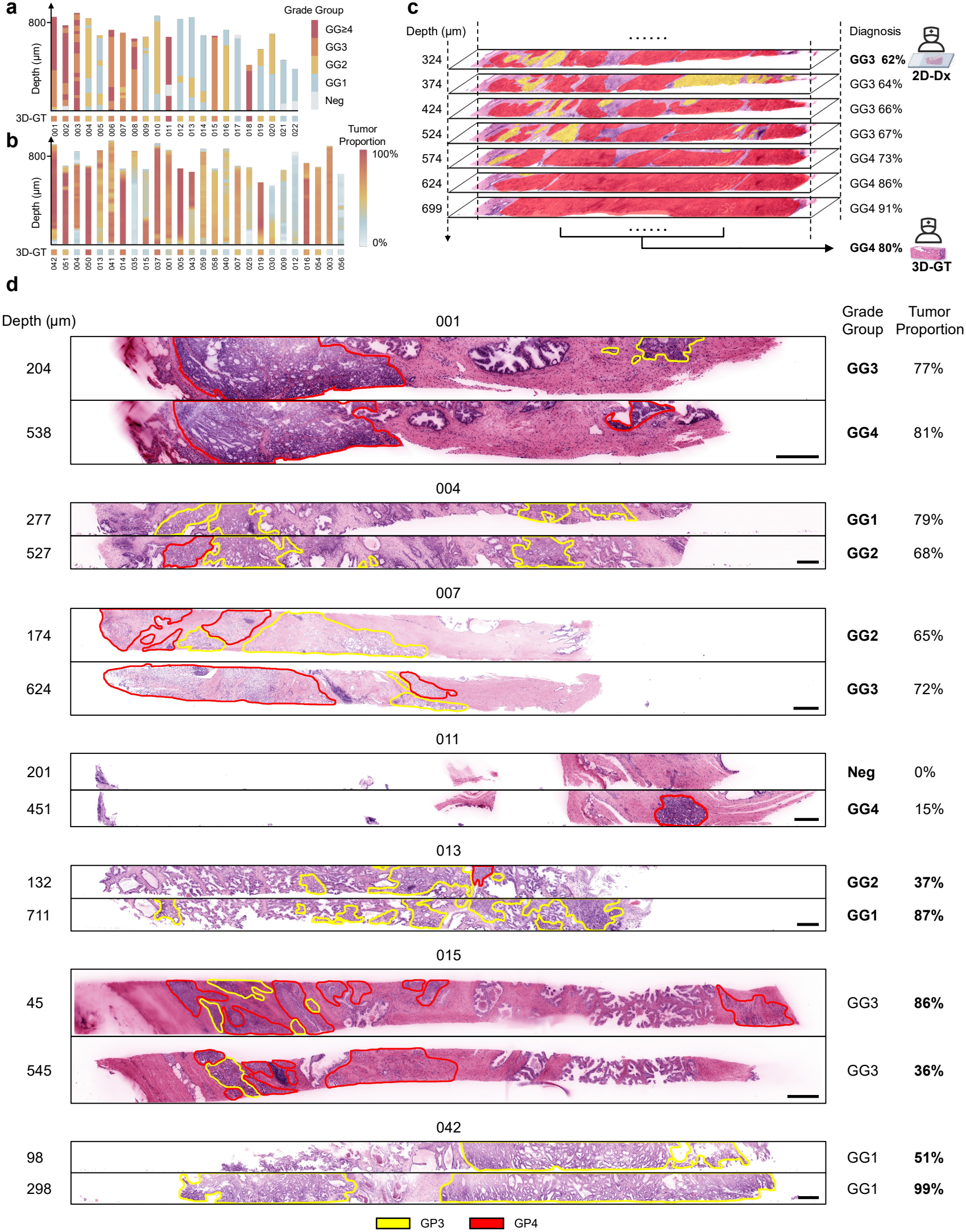
Axial heterogeneity of grade group and tumor proportion in prostate needle biopsies. (a, b) Axial profiles of grade group (GG) and tumor proportion (TP) for the heterogeneous subsets of Fig. 3h and i, respectively. Colored squares below the columns indicate whole-volume values from the expert-derived 3D ground truth (3D-GT). (c) Schematic showing how within-specimen variation in GG and TP with depth can lead to discordance between the simulated 2D clinical diagnosis baseline (2D-Dx) and 3D-GT. (d) Paired axial sections at different depths from representative specimens in a and b. The left labels show section depth (μm), and the right labels show GG and TP. Boldface highlights differences in GG between paired sections in specimens 001, 004, 007, 011 and 013 and marked differences in TP in specimens 013, 015 and 042. Scale bar, 500 μm.

**Extended Data Figure 13.**
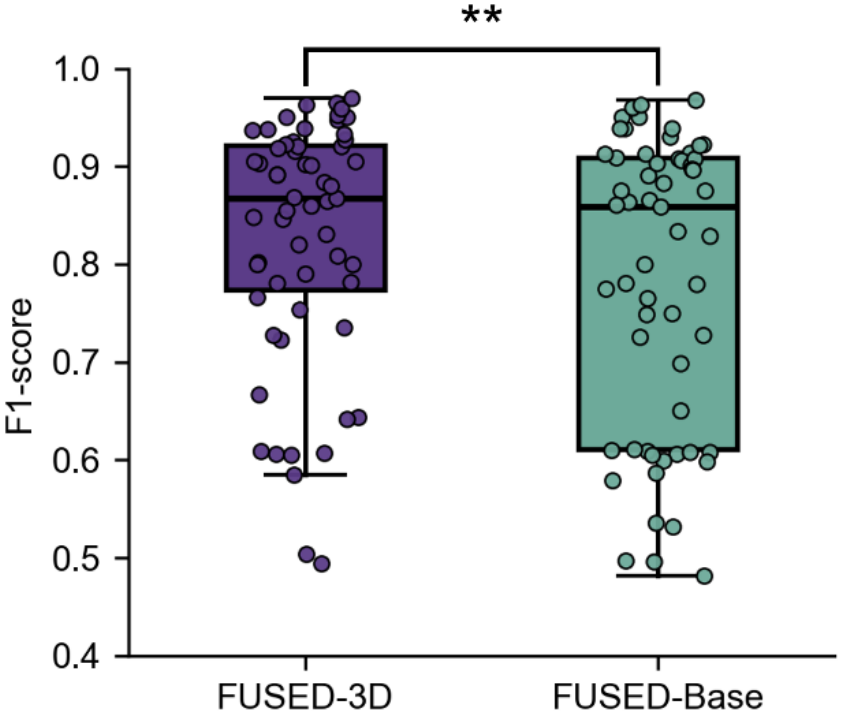
Sample-level F1 scores for three-class patch classification by FUSED-3D and FUSED-Base. The box plots summarize F1 scores for individual specimens in the same cohort. FUSED-3D yielded higher F1 scores than FUSED-Base (** P < 0.01, two-sided paired t-test described in Methods). Boxes denote interquartile ranges (IQRs), with center lines marking the medians. Whiskers follow the 1.5×IQR rule, and dots show individual specimens.

**Extended Data Figure 14.**
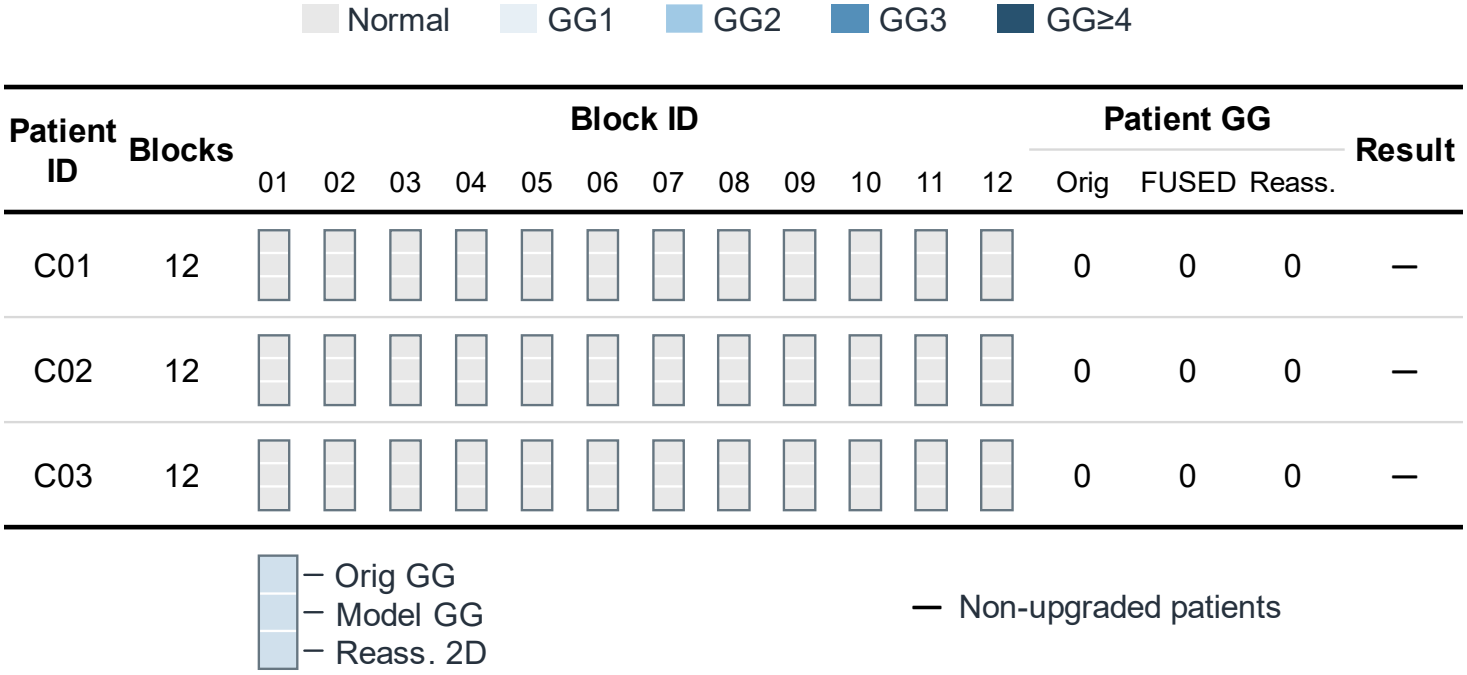
Whole-slide image (WSI)-negative control cohort. Three randomly selected patients (C01–C03) whose original WSIs showed no tumor contributed 36 archived prostate needle biopsy blocks. FUSED-3D classified all 36 blocks as normal and predicted no upgrades. All blocks were re-embedded in paraffin and recut. Pathological reassessment of the new sections revealed no tumor in any of the 36 blocks, consistent with the original diagnoses and FUSED-3D predictions. For each patient, the table lists the original diagnosis, FUSED-3D prediction and reassessed grade of each block. Patient-level grade groups are summarized on the right. “Orig GG”, “Model GG” and “Reass. 2D” denote the historical grade group (GG), the FUSED-3D-predicted GG and the reassessed GG, respectively. A value of 0 denotes no tumor. An em dash marks patients without upgrading.

**Extended Data Figure 15.**
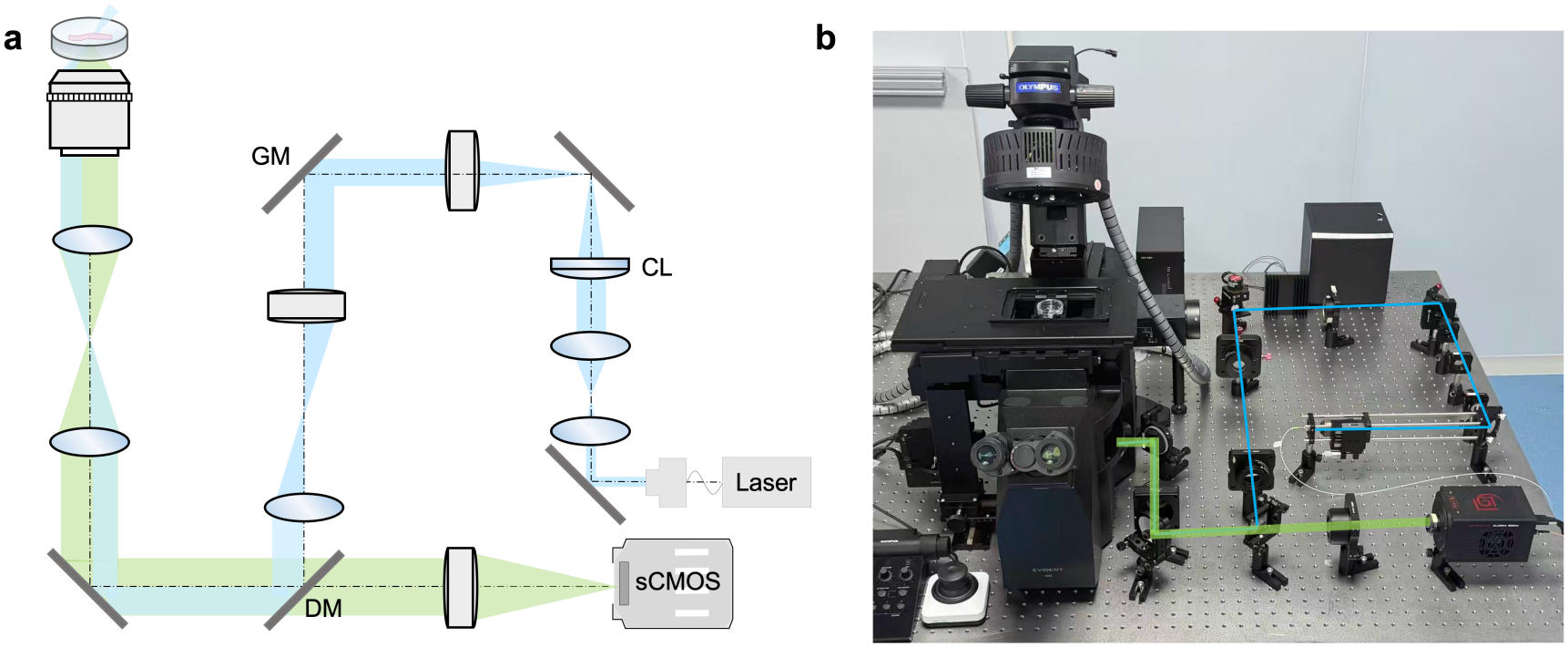
Oblique line scan (OLS) fluorescence microscope for 3D biopsy imaging. (a) Optical schematic. A cylindrical lens (CL) shapes the excitation beam, which is offset laterally at the objective pupil to form an inclined light sheet. A galvanometric mirror (GM) sweeps the excitation line across the detection focal plane. Fluorescence reaches the scientific complementary metal–oxide–semiconductor (sCMOS) camera through a dichroic mirror (DM). The synchronized rolling shutter tracks the line image, forming a virtual slit that suppresses out-of-focus fluorescence. (b) Photograph of the OLS microscope. In both panels, blue indicates the excitation path and green indicates the fluorescence detection path. Images were acquired with a 20×/0.45 objective at 1 μm axial intervals.

**Extended Data Figure 16.**
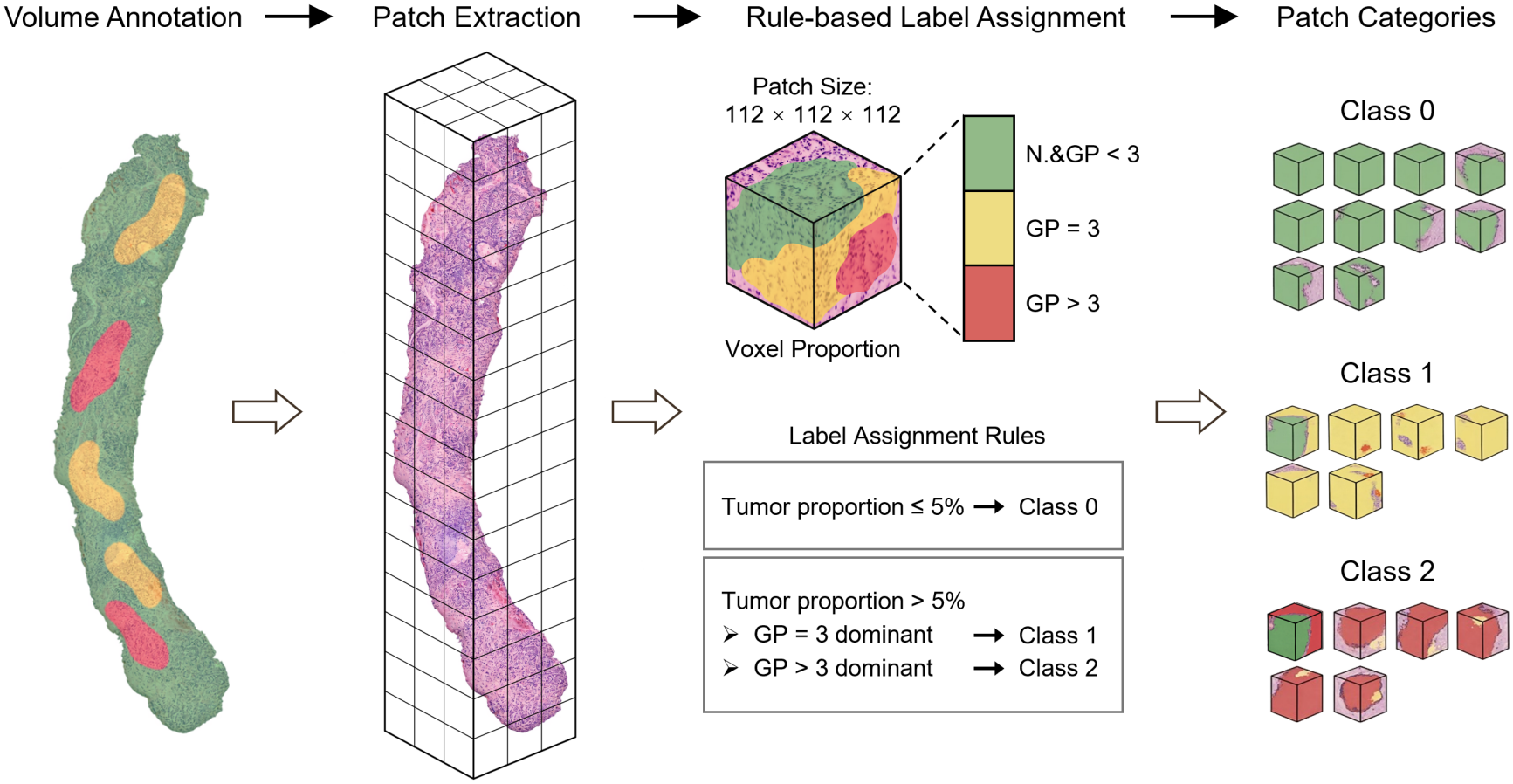
Workflow for generating 3D patch labels. Pathologists provided annotations spanning each 3D pathology volume. We then partitioned the annotated volumes into 3D patches of 112 × 112 × 112 voxels. We used the voxel fractions of the annotated tissue components in each patch to assign its label according to the predefined rules in Methods. The three classes were normal tissue or Gleason pattern (GP) < 3, GP = 3 and GP > 3. The labeled patches formed a three-class 3D patch dataset for model training and evaluation.

**Extended Data Table 1.** Prostate biopsy cohorts and distribution of 3D patches.

| **a Study cohorts and specimen sources** |  |  |  |  |
| **Cohort** | **Source** | **Patients** | **Biopsy specimens** | **FFPE blocks** |
|---|---|---|---|---|
| Model development sources | In-house fresh biopsies | 53 | 152 | – |
|  | TCIA | 8 | 14 | – |
|  | *Subtotal* | 61 | 166 | – |
| Independent testing | TCIA | 42 | 59 | – |
| Retrospective evaluation | Tongji Hospital | 13 | – | 156 |
| WSI-negative controls | Tongji Hospital | 3 | – | 36 |
| **Total** |  | **119** | **225** | **192** |
| **b 3D patch datasets** |  |  |  |  |
| **(i) Source and annotation status** |  |  |  |  |
| **Dataset** | **Source** | **Labeled patches** | **Unlabeled patches** | **Total patches** |
| Model development | In-house fresh biopsies | 16,000 | 37,589 | 53,589 |
|  | TCIA | 4,000 | 10,000 | 14,000 |
|  | *Subtotal* | 20,000 | 47,589 | 67,589 |
| Independent testing | TCIA | 9,960 | 0 | 9,960 |
| **Total** |  | **29,960** | **47,589** | **77,549** |
| **(ii) Patch allocation for training and validation within each fold** |  |  |  |  |
| **Procedure** | **Subset or stage** | **Labeled patches** | **Unlabeled patches** | **Total available** |
| Five-fold cross-validation | Training (80%) | 16,000 | – | 16,000 |
|  | Validation (20%) | 4,000 | – | 4,000 |
| SVFA | Training | 16,000 | 0 | 16,000 |
| S-DSD | Stage 1, pretraining | 16,000 | 47,589 | 63,589 |
|  | Stage 2, joint supervision | 16,000 | 0 | 16,000 |
| **(iii) Class distribution in the independent test set** |  |  |  |  |
| **Reference class** | **Normal tissue or GP < 3** | **GP = 3** | **GP > 3** | **Total** |
| Test patches | 3,285 | 3,327 | 3,348 | **9,960** |
| Proportion (%) | 33.0 | 33.4 | 33.6 | **100.0** |

**a**. No patient belonged to more than one cohort. Fresh biopsies were collected primarily at Tongji Hospital. Public data were drawn from the PCa\_Bx\_3Dpathology collection in The Cancer Imaging Archive (TCIA). The same 59 cancer-positive cores were used for patch-level and whole-core testing.
**b**. Non-overlapping patches measured 112 × 112 × 112 voxels. We randomly divided the 20,000 labeled development patches into five equal folds. Training stages reused the same labeled subset. The 63,589 patches available for pretraining include all 47,589 unlabeled patches.
FFPE, formalin-fixed paraffin-embedded. WSI, whole-slide image. GP, Gleason pattern. SVFA, slice-to-volume feature aggregator. S-DSD, semi-supervised decoupled sequential distillation. Dashes indicate that a category does not apply.

